# Flex-M enables sample-multiplexed single-cell RNA and ATAC profiling

**DOI:** 10.64898/2026.12.09.772781

**Authors:** Min Chul Jeon, Kyunghyuk Park, Kwon Joong Na, Young Tae Kim, Jong-Il Kim, Jaeyong Choi

## Abstract

Single-cell multiome assays enable joint profiling of gene expression and chromatin accessibility, but combining these measurements with sample multiplexing and probe-based RNA detection remains challenging. Here, we introduce Flex-M, a sample-multiplexed RNA and chromatin accessibility profiling method that combines sample-barcoded Tn5 tagmentation with the GEM-X Flex v2 workflow. Across four peripheral blood mononuclear cell donors, donor assignments based on RNA and chromatin accessibility showed 99.73% concordance. Droplets containing two or more nuclei from multiple donors, which are typically discarded as multiplets, were resolved into donor-specific RNA and chromatin accessibility profiles, increasing usable data by approximately 5.5%. Flex-M preserved RNA expression profiles comparable to those of native Flex while achieving a median of 2,823 unique molecular identifiers per cell, exceeding 10x Multiome (2,113) and retaining much of the RNA yield of native Flex (4,291). Although Flex-M recovered fewer fragments per cell than 10x Multiome, approximately 92% of its peaks overlapped those detected by 10x Multiome. Flex-M showed consistently higher fractions of fragments overlapping called peaks and candidate cis-regulatory elements from the Encyclopedia of DNA Elements across multiple comparisons. Furthermore, Flex-M exhibited higher fragment density at promoter- and enhancer-associated regulatory elements relative to genomic backgrounds than 10x Multiome. Cell-type accessibility profiles recovered lineage-associated chromatin signatures and prioritized reference-supported regulatory candidates with recovery comparable to that of 10x Multiome for small candidate sets. Flex-M thus combines robust probe-based RNA profiling, efficient sample multiplexing, and chromatin accessibility measurements enriched for regulatory regions while recovering valuable data from otherwise discarded mixed-donor droplets.

## Introduction

Joint profiling of gene expression and chromatin accessibility at single-cell resolution provides a means to investigate transcriptional states and their underlying regulatory landscape. Conventional 10x Multiome combines RNA profiling with the assay for transposase-accessible chromatin (ATAC) within the same cell but lacks the pre-droplet sample indexing available in GEM-X Flex v2 (10x Genomics, 2022, 2025a). Although genotype-based demultiplexing can distinguish cells from genetically distinct donors (Kang et al., 2018; Huang et al., 2019), it cannot resolve samples from the same donor processed under different experimental conditions. Moreover, droplets containing multiple nuclei from different donors can be identified but are typically discarded because their RNA and ATAC profiles cannot be separated by donor. Several approaches, including SNuBar (Wang et al., 2021), MuMu (Li and Haydar, 2024), MULTI-ATAC (Conrad et al., 2025), and SUM-seq (Lobato-Moreno et al., 2025), have enabled sample-multiplexed profiling of chromatin accessibility and gene expression. MuMu and SNuBar introduce sample-specific oligonucleotide barcodes during tagmentation, whereas MULTI-ATAC employs lipid-modified oligonucleotides for nuclear labeling, allowing sample assignment and detection of cross-sample multiplets. However, because individual endogenous RNA molecules are not independently sample-indexed, RNA profiles from these multiplets cannot be resolved using the sample barcodes and are excluded from downstream analyses. SUM-seq addresses this limitation by incorporating sample-specific barcodes into both ATAC fragments and RNA molecules, enabling the resolution of cross-sample multiplets. Unlike the oligo(dT)-primed reverse transcription used in SUM-seq, probe-based RNA detection offers the potential advantage of greater tolerance to RNA fragmentation, particularly in samples with compromised RNA integrity (Wang et al., 2024). We therefore sought to combine the advantages of probe-based RNA detection with sample-multiplexed chromatin accessibility profiling.

We developed Flex-M by incorporating sample-barcoded Tn5 tagmentation into the GEM-X Flex v2 workflow. We designed Tn5 transposomes with 3′-extended adapters, adapting the strategy described by Xie et al. (2023) to allow tagmented DNA fragments to acquire cell barcodes through the Flex workflow. Nuclei underwent sample-barcoded tagmentation, followed by fixation and hybridization with Flex v2 RNA probes. During droplet generation, both modalities acquired a shared cell barcode while retaining their independent sample identities. This design enables paired RNA–ATAC profiling and recovery of donor-specific profiles from droplets containing nuclei from different donors.

We evaluated Flex-M using peripheral blood mononuclear cells (PBMCs) from four donors, alongside native Flex RNA and 10x Multiome datasets. We examined whether the assay could reliably assign sample identity across both modalities and preserve transcriptional profiles. Cell types were identified from RNA expression profiles, and ATAC fragments were aggregated into cell-type pseudobulk profiles to assess chromatin accessibility patterns and prioritize accessible regulatory regions. These experiments allowed us to assess both the multiplexing capability of Flex-M and the biological information provided by its chromatin accessibility measurements. By leveraging the established GEM-X Flex v2 workflow rather than relying on 10x Multiome, Flex-M offers a more cost-efficient and accessible approach to sample-multiplexed RNA–ATAC profiling.

## Materials and Methods

### Human samples and library construction

Human PBMCs were obtained from Seoul National University Hospital with written informed consent and approval from the Institutional Review Board (IRB No. 2404-054-1528). Flex-M and 10x Multiome libraries were prepared from cryopreserved PBMC aliquots from four donors (020, 021, 025 and 026), whereas native Flex included three of these donors (020, 021 and 026). For the three shared donors, native Flex and 10x Multiome libraries were prepared from the same nuclei preparations, whereas Flex-M libraries were prepared separately from cryopreserved PBMC aliquots from the same donors.

#### Barcoded Tn5 assembly

Sample-barcoded Tn5 transposomes were assembled using recombinant Tn5 transposase (Diagenode) and annealed mosaic-end adapter duplexes. The adapters incorporated a pCS1-compatible capture handle for cell barcode ligation and paired s5/s7 indices for sample identification. The final assembled Tn5 dimer concentration was 0.682 µM. Custom oligonucleotide sequences and sample barcode combinations are provided in Supplementary Table S1.

#### Nuclei isolation and tagmentation

Nuclei were isolated from cryopreserved PBMCs according to the 10x Genomics nuclei isolation protocol (10x Genomics, 2025c). For each sample, approximately 100,000 nuclei were divided into two reactions of 50,000 nuclei and tagmented using 20 nM sample-barcoded Tn5 at 37 °C for 30 min. Following tagmentation, nuclei were washed and fixed with 4% formaldehyde for 16–24 h at 4 °C (10x Genomics, 2025b). Fixed nuclei were processed for probe and sample barcode hybridization according to the GEM-X Flex v2 workflow (10x Genomics, 2025a).

#### Droplet generation and library preparation

Approximately 116,000 nuclei from four samples were loaded to target recovery of 80,000 nuclei. The standard preamplification reaction was supplemented with an ATAC pTR2 primer. Following purification, the amplified product was divided equally for RNA and ATAC library construction. ATAC libraries were generated by polymerase chain reaction (PCR) using Illumina-compatible indexed P5 and P7 primers with quantitative PCR (qPCR)-guided amplification and double-sided solid-phase reversible immobilization (SPRI) bead size selection. RNA libraries were generated according to the GEM-X Flex v2 protocol. Native Flex and 10x Multiome libraries were prepared according to the respective 10x Genomics protocols (10x Genomics, 2022, 2025a). Detailed experimental procedures are provided in the Supplementary Methods.

### Sequencing, read processing and donor demultiplexing

#### Sequencing and RNA processing

Libraries from all three platforms were sequenced on a NovaSeq X Plus instrument (Illumina). Flex-M libraries were sequenced using 150-bp paired-end reads. RNA reads were trimmed to 54 bp for Read 1 and 50 bp for Read 2 before processing. Flex-M and native Flex RNA reads were processed using Cell Ranger multi v10.1.0 with the GRCh38-2024-A reference and the GEM-X Flex v2 human transcriptome probe set. RNA and ATAC reads from 10x Multiome were processed using Cell Ranger ARC v2.2.0 with the GRCh38-2024-A ARC reference. Computational analyses were performed using the computing server at the Genomic Medicine Institute Research Service Center. Sequencing depth and library saturation metrics are provided in the Supplementary Methods.

#### ATAC processing

Flex-M ATAC reads were processed using a custom Nextflow v24.10.6 workflow (Di Tommaso et al., 2017) adapted from PUMATAC (De Rop et al., 2024). Cell barcodes and sample-specific s5/s7 indices were extracted using an in-house script. Read pairs were retained when both indices identified the same sample. Genomic sequences were trimmed using Cutadapt v5.2 (Martin, 2011) and aligned to the GRCh38 reference using BWA-MEM v0.7.19 (Li, 2013). Alignments were processed with SAMtools v1.22.1 (Li et al., 2009). Properly paired alignments with mapping quality ≥30 were used for fragment generation. Fragment coordinates were adjusted for Tn5 insertion offsets, and duplicate fragments were collapsed based on genomic coordinates and cell barcodes. ATAC library duplication and sequencing saturation were assessed using read-level deduplication and subsampling (Supplementary Methods).

#### Donor demultiplexing

RNA and ATAC sample identities in Flex-M were determined independently using RNA sample barcodes and ATAC s5/s7 indices, respectively. Donor identities in 10x Multiome were inferred using cellSNP-lite v1.2.3 and Vireo v0.5.9 (Huang et al., 2019; Huang and Huang, 2021), with reference single-nucleotide polymorphisms (SNPs) from the 1000 Genomes Project Phase 3 panel (The 1000 Genomes Project Consortium, 2015). Inferred genotypes were matched to donor identities using whole-genome sequencing data.

#### Donor concordance and multiplet recovery

RNA–ATAC donor concordance in Flex-M was evaluated using droplets with exactly one donor assignment in each modality, requiring at least 100 unique ATAC fragments for ATAC donor detection. Downstream RNA quality control (QC) was not applied for concordance assessment. RNA and ATAC profiles were subsequently linked using both sample identity and cell barcode, allowing profiles from mixed-donor droplets to be recovered and processed separately. RNA unique molecular identifier (UMI) counts, detected genes, mitochondrial fractions and CellTypist confidence were compared between final RNA profiles from single- and mixed-donor droplets using two-sided Mann–Whitney *U* tests; cell-type composition across T cells, monocytes, the combined natural killer/innate lymphoid cell (NK/ILC) population and other cell types was compared using a chi-squared test. ATAC fragment counts, transcription start site (TSS) enrichment and fraction of fragments in peaks (FRiP) using platform-specific peaks were compared using two-sided Mann–Whitney *U* tests among profiles with at least 100 unique canonical fragments.

### Cell filtering, cell-type annotation and RNA integration

RNA quality control was performed using Scanpy v1.11.5 (Wolf et al., 2018). Cells with fewer than 1,000 UMIs or fewer than 500 detected genes were excluded. Mitochondrial UMI fractions were required to be below 10% for Flex-M and native Flex and below 20% for 10x Multiome. Doublet scores were calculated using Scrublet v0.2.3 (Wolock et al., 2019), with score thresholds of 0.02, 0.07 and 0.10 for Flex-M, native Flex and 10x Multiome, respectively.

Cell types were assigned from RNA expression profiles using CellTypist v1.7.1 with the Immune_All_High model (Domínguez Conde et al., 2022). Cells with annotation confidence scores >0.5 were retained and grouped into seven broad PBMC populations: T cells, monocytes, NK/ILC cells, B cells, dendritic cells (DCs), plasmacytoid dendritic cells (pDCs) and plasma cells.

RNA profiles from all four donors were integrated using scVI (scvi-tools v1.4.2; Lopez et al., 2018; Gayoso et al., 2022). The model was trained using 2,000 highly variable genes selected by the Seurat v3 method (Stuart et al., 2019) and a 30-dimensional latent space, with library as the batch variable and donor identity as a categorical covariate. Integration performance was evaluated using the local inverse Simpson’s index (LISI), k-nearest-neighbor batch-effect test (kBET), average silhouette width (ASW) and nearest-neighbor cell-type purity (Korsunsky et al., 2019; Büttner et al., 2019). ATAC fragments were aggregated by cell type for pseudobulk accessibility analyses. Detailed filtering and integration parameters are provided in the Supplementary Methods.

### RNA expression benchmarks

RNA expression was compared across the three shared donors using 18,132 genes included in the GEM-X Flex v2 probe panel. Gene detection was evaluated at the observed RNA depth and after multinomial downsampling to 2,000 UMIs per cell.

For pseudobulk expression comparisons, cell numbers were matched between Flex-M and native Flex within each donor and cell type. Raw counts were aggregated by cell type, normalized to counts per million (CPM) and log-transformed. Pearson correlations were calculated using all probe-panel genes and, separately, genes with CPM ≥1 in either platform.

### ATAC fragment profiles and regulatory-region enrichment

ATAC analyses were performed using cells containing at least 100 unique canonical fragments. Fragment-length distributions were calculated from individual fragments, and TSS enrichment profiles and per-cell TSS enrichment scores were calculated using ArchR v1.0.3 (Granja et al., 2021).

Peaks were called using MACS3 v3.0.4 (Zhang et al., 2008). Peak fold enrichment was quantified using the MACS3 narrowPeak signalValue from independently called platform-specific peaks. Cross-platform peak overlap was evaluated using 500-bp windows centered on peak summits. A pooled common set of 130,543 peaks was generated by a single peak call on combined fragments from Flex-M and 10x Multiome after applying the minimum ATAC fragment threshold of 100 unique canonical fragments per cell.

FRiP was calculated for each cell using independently called peaks, depth-matched peak sets and the pooled common peak set, requiring at least 1 bp of overlap between fragments and peaks. Median FRiP values were then compared between platforms. Fragment overlap with candidate cis-regulatory elements (cCREs) in the Encyclopedia of DNA Elements (ENCODE) Registry v4 was evaluated using the same interval-overlap approach (ENCODE Project Consortium, 2020; Moore et al., 2026). Insertion-site enrichment was calculated per cell as the fraction of the two offset-corrected fragment endpoints (start and end − 1) falling within merged intervals, using twice the number of canonical fragments as the denominator.

For compositional analyses, fragments were assigned to a single class based on at least 1 bp of overlap with the original ENCODE cCRE intervals and the following priority: promoter-like signatures (PLS) > proximal enhancer-like signatures (pELS) > distal enhancer-like signatures (dELS) > other cCREs > outside cCREs. Class-specific fragment density enrichment was evaluated independently for PLS, pELS and dELS relative to width- and guanine–cytosine (GC) content-matched genomic background intervals. Cell and fragment depth matching procedures are described in the Supplementary Methods.

### Pseudobulk accessibility and motif enrichment

Fragments were assigned to the pooled common peak set by at least 1 bp of overlap, counting each fragment once per overlapping peak. Pseudobulk counts were CPM-normalized and log-transformed. Pearson correlations were calculated across peaks with nonzero counts in at least one platform. Cell-type-specific peak calling was also performed after matching cell and fragment numbers between platforms.

Cell-type marker regions were identified using SnapATAC2 v2.9.0 (Zhang et al., 2024) after matching cell numbers and total fragment counts within each donor and cell type. Transcription factor (TF) motif enrichment was evaluated using human cisBP motifs (Weirauch et al., 2014), with the union of cell-type marker regions within each platform as the background. Motif enrichment *P* values were corrected using the Benjamini–Hochberg (BH) method. Representative lineage-associated TF motifs reported by Jin et al. (2025) were examined to assess the biological relevance of the recovered accessibility signatures.

Genomic accessibility profiles at representative loci were generated from cell-type pseudobulk fragments and normalized to genome-wide fragment counts.

### Independent reference accessibility and regulatory candidate prioritization

Reference-supported accessible regions were defined using published cell-type-associated marker peaks from an independent PBMC single-cell ATAC sequencing (scATAC-seq) study (Jin et al., 2025). Published marker peaks from T-cell and monocyte subtypes were combined into their corresponding broad cell types, and NK-cell marker peaks were used as a reference for NK/ILC cells. ENCODE cCREs overlapping the corresponding reference peaks by at least 1 bp were defined as reference-supported accessible regions.

Each gene was assigned to the cell type in which it showed the highest pseudobulk RNA expression in Flex-M. Candidate cCREs within ±100 kb of each gene’s annotated TSSs were prioritized by cell-type pseudobulk ATAC accessibility in Flex-M and 10x Multiome. The RNA-only baseline prioritized the same candidates by proximity to the TSS.

Candidate recovery was evaluated as the proportion of reference-supported gene–region pairs recovered when selecting between 1 and 50 candidates per gene. Differences between prioritization approaches were estimated using 2,000 paired gene-level bootstrap iterations. Representative reference-supported candidates near *CAMK4* and *CCR2* were visualized using cell-type pseudobulk accessibility tracks.

### Cost estimation

Reagent and sequencing costs were estimated for four-sample experiments using commercial reagent list prices and the cost of additional reagents required for Flex-M. Target cell numbers were set at 80,000 for native Flex and Flex-M, 30,000 for genotype-pooled 10x Multiome and 40,000 for 10x Multiome without pooling. The same ATAC sequencing depth was assumed for Flex-M and 10x Multiome. Costs were calculated per target cell and per estimated retained cell. For genotype-pooled 10x Multiome, a total multiplet rate of 24.14% was estimated using the Satija Lab multiplexing cost calculator (Hafemeister and Satija, n.d.) and all modeled multiplets were assumed to be excluded. Detailed calculations are provided in the Supplementary Methods and Supplementary Table S2.

## Results

### Flex-M enables donor-resolved RNA–ATAC profiling from pooled samples

To extend the sample-indexing capability of GEM-X Flex v2 to chromatin accessibility profiling, we incorporated sample-barcoded Tn5 tagmentation into the existing RNA workflow. Chromatin and RNA were independently labeled with sample-specific barcodes before droplet partitioning, after which both modalities acquired a shared cell barcode. This design enables paired RNA–ATAC profiling while retaining independent sample identities for both modalities (Fig. 1a, b; Fig. S1).

**Figure 1.**
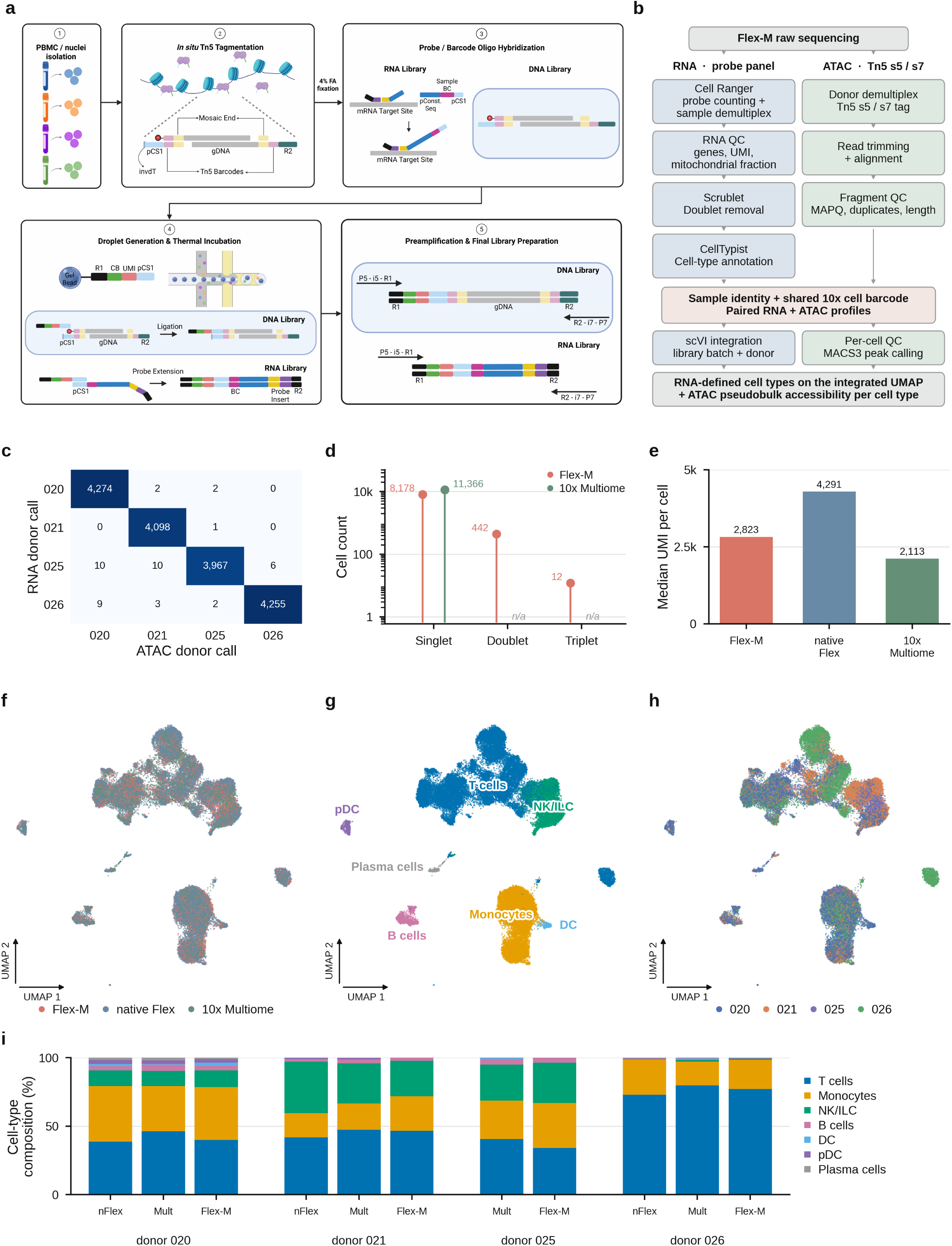
Flex-M workflow, donor multiplexing, RNA performance and integrated PBMC profiles. (a) Overview of the Flex-M protocol showing nuclei isolation, in situ sample-barcoded Tn5 tagmentation before fixation, Flex v2 probe/sample-barcode hybridization, droplet barcode attachment and branch-specific RNA and ATAC library preparation. (b) Computational processing of the two modalities, showing independent RNA- and s5/s7-based ATAC donor calls, shared 10x cell barcodes, donor identity-based pairing and downstream cell-type analysis. Genotype-based demultiplexing of 10x Multiome is described in Materials and Methods. (c) RNA versus ATAC donor assignments among 16,639 droplets with exactly one Cell Ranger RNA donor call and exactly one ATAC donor supported by ≥100 unique fragments. Downstream RNA QC was not applied for this comparison; droplets with missing, ambiguous or multiple calls were excluded. The diagonal contains 16,594 droplets (99.73% agreement) and the off-diagonal contains 45. (d) Donor-resolved profiles by donor multiplicity within droplets: Flex-M recovered 8,178 singlet-derived profiles, 442 profiles from 221 two-donor droplets, and 12 profiles from four three-donor droplets; independent RNA and ATAC sample tags enabled Flex-M to retain donor-resolved profiles from these mixed-donor droplets. 10x Multiome multiplets identified by genotype-based demultiplexing could not be resolved by donor and were excluded; 22,439 of 32,025 barcodes were retained after demultiplexing. (e) Median RNA UMIs per cell in the three-donor RNA benchmark were 2,823 for Flex-M, 4,291 for native Flex and 2,113 for 10x Multiome. (f–h) The same uniform manifold approximation and projection (UMAP) visualization of the scVI latent representation of 44,258 cells across donors 020/021/025/026, colored by platform, broad cell type and donor, respectively: Flex-M 8,632; native Flex 24,260; 10x Multiome 11,366. The donor totals were 15,518, 10,051, 4,392 and 14,297, respectively; donor 025 had no native Flex sample. (i) Broad immune-cell composition by donor and platform. Donor 026 was enriched for T cells across platforms. Platform colors are Flex-M (coral), native Flex (blue-grey) and 10x Multiome (green).

We assessed donor assignment in PBMCs from four donors, each labeled with distinct RNA and Tn5 sample barcodes. RNA- and ATAC-derived donor assignments agreed in 99.73% of 16,639 droplets with a single donor assignment in each modality (Fig. 1c). Independent sample indexing also enabled the recovery of donor-specific profiles from droplets containing two or more nuclei from different donors. In conventional genotype-based demultiplexing workflows, such multiplets can be identified but are typically excluded from downstream analyses because their molecular profiles cannot be separated by donor. Among 8,403 droplets in the final quality-controlled cohort, 225 contained nuclei from different donors and yielded 454 donor-resolved profiles. Their recovery increased the final dataset from 8,178 singlet-derived profiles to 8,632 donor-resolved profiles, an increase of approximately 5.5% in usable data (Fig. 1d).

We next assessed the effect of ATAC profiling on RNA performance. Across the three donors shared with native Flex, Flex-M retained much of the RNA yield of native Flex, recovering a median of 2,823 UMIs per cell compared with 4,291 for native Flex and 2,113 for 10x Multiome (Fig. 1e). Flex-M also showed higher gene detection than 10x Multiome, both at the observed RNA depth and after matching UMI counts (Fig. S2b, c). We further assessed whether profiles recovered from mixed-donor droplets retained RNA quality comparable to that of singlet-derived profiles. The recovered profiles showed comparable RNA UMI counts, gene detection, mitochondrial RNA fractions, cell-type annotation confidence and cell-type composition (Fig. S3a–e). These findings indicate that Flex-M can increase the usable cell yield through mixed-donor profile recovery with comparable RNA quality. The RNA quality was also generally consistent across donors within each platform (Fig. S3f, g).

Beyond these quality metrics, we examined whether Flex-M preserved biologically meaningful transcriptional profiles. We integrated RNA data from 44,258 cells across Flex-M, native Flex and 10x Multiome using scVI (Lopez et al., 2018) and observed that cells from all three platforms clustered according to their cell-type identities (Fig. 1f–h). Cell-type pseudobulk RNA expression profiles were highly correlated between Flex-M and native Flex (Fig. S4a), and quantitative evaluation using LISI, kBET and silhouette scores supported platform and donor mixing while preserving cell-type identity (Fig. S4b–e). Donor-specific differences in cell-type composition were also consistently observed across platforms (Fig. 1i). These results demonstrate that Flex-M preserves biological features of the transcriptome.

### Flex-M ATAC fragments are enriched in accessible regulatory regions

Having established that Flex-M preserved RNA quality and cell-type-associated transcriptional profiles, we next evaluated its chromatin accessibility readout against 10x Multiome. After ATAC quality control, 8,232 Flex-M and 11,366 10x Multiome cells remained. Flex-M recovered substantially fewer ATAC fragments per cell, with a median of 336 compared with 20,049 in 10x Multiome (Fig. 2a). Fragment-length distributions revealed higher proportions of both short and long fragments in Flex-M (Fig. 2b). Despite its lower fragment yield, Flex-M showed stronger Tn5 insertion enrichment around TSSs than 10x Multiome (Fig. 2c). As with the RNA analysis, we examined the quality of ATAC profiles recovered from mixed-donor droplets. These profiles exhibited fragment counts, TSS enrichment and FRiP comparable to those of singlet-derived profiles (Fig. S5a–c). ATAC quality was also generally consistent across donors within each platform (Fig. S5d–f). The higher TSS enrichment of Flex-M was also evident at the individual cell level (Fig. S6a).

**Figure 2.**
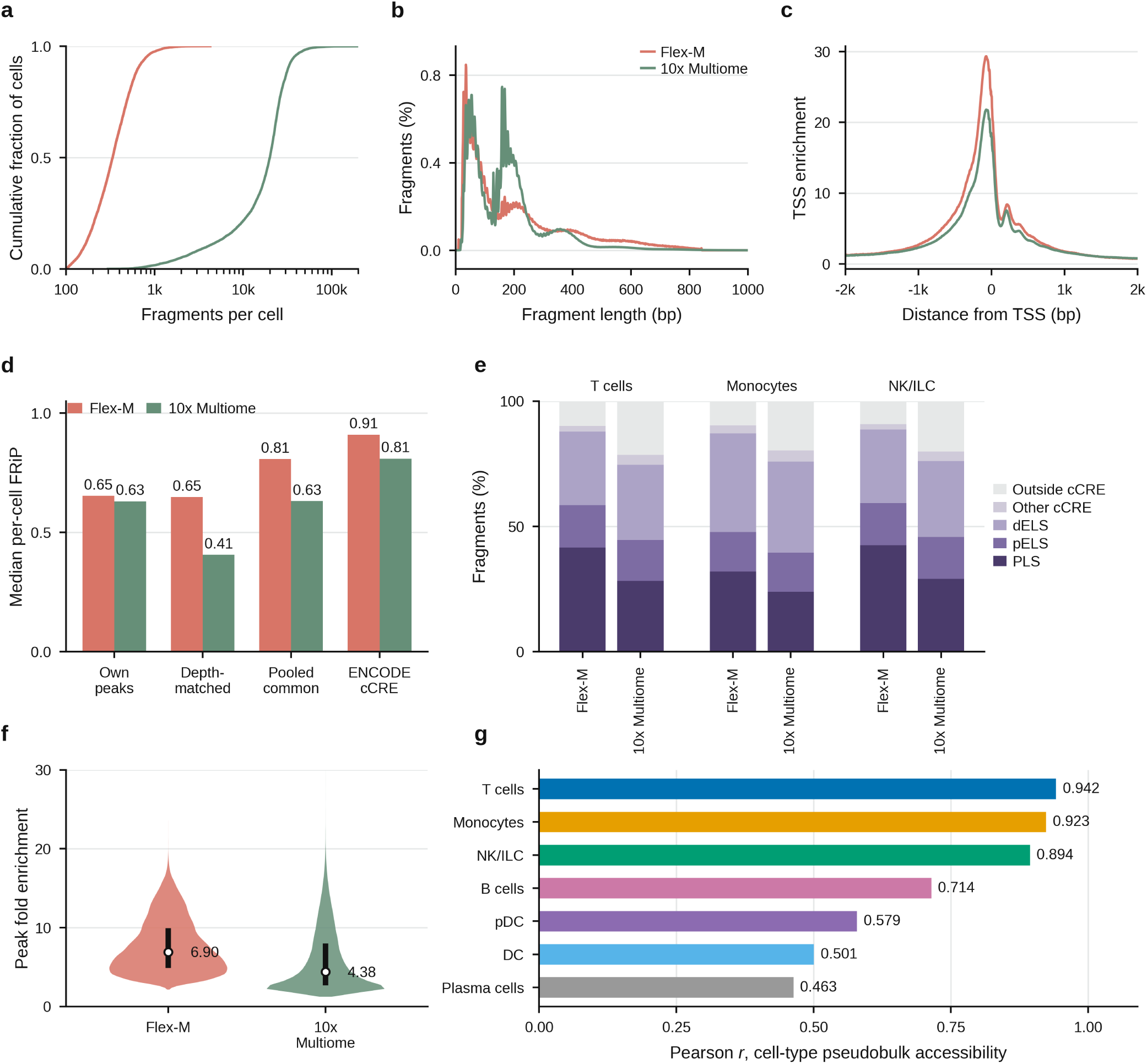
Chromatin-accessibility fragment yield and regulatory-region enrichment in Flex-M. ATAC analyses used cells with ≥100 unique canonical fragments and fragment-to-region intersection of ≥1 bp unless specified otherwise. (a) Empirical cumulative distributions of unique ATAC fragments per cell (median 336 versus 20,049); the logarithmic x-axis begins at the ≥100-fragment threshold. (b) Library-specific fragment-length distributions, with higher proportions of both short and long fragments in Flex-M. (c) TSS enrichment profiles (TSS ±2 kb) calculated using ArchR v1.0.3. Smoothed maxima were 29.34 and 21.80 for Flex-M and 10x Multiome, respectively, both at −71 bp. (d) Median per-cell fraction of fragments in peaks (FRiP) or ENCODE cCRE intervals for Flex-M and 10x Multiome: platform-specific own peaks (0.653 versus 0.630), peaks re-called after donor × cell-type cell-and-fragment matching (0.648 versus 0.406), the pooled common 130,543-peak set (0.807 versus 0.631), and ENCODE cCREs (0.909 versus 0.809). The own-peak sets contained 37,082 Flex-M and 129,491 10x Multiome peaks. The pooled common set was called once using combined fragments from both platforms; only the depth-matched category controls both cell and fragment numbers. (e) Fraction of ATAC fragments assigned to ENCODE cCRE v4 classes for T cells, monocytes and NK/ILC using ≥1-bp overlap and the class-priority rule described in Materials and Methods; ‘Other cCRE’ aggregates minor registry categories. (f) MACS3 narrowPeak fold-enrichment distributions (medians 6.90 and 4.38). White dots indicate medians and thick black bars indicate interquartile ranges. Peaks were called independently for each platform, and fold-enrichment estimates were influenced by peak selection and fragment depth. The plotted y-axis is restricted to 0–30; the maximum observed values are 23.6 for Flex-M and 51.0 for 10x Multiome, and extreme Multiome values lie beyond the plotted range. (g) Pearson correlation of log(1 + CPM)-normalized cell-type pseudobulk ATAC accessibility across the pooled 130,543-peak set, excluding regions with zero counts in both platforms. Fragments were counted once per overlapping peak (≥1 bp); donors were pooled at full depth without matching cell or fragment counts. Pearson *r* was 0.942 for T cells, 0.923 for monocytes, 0.894 for NK/ILC, 0.714 for B cells, 0.579 for pDC, 0.501 for DC and 0.463 for plasma cells.

Given the strong TSS enrichment observed in Flex-M, we next examined whether the recovered ATAC fragments were preferentially concentrated within accessible chromatin regions. MACS3 peak calling identified 37,082 peaks in Flex-M and 129,491 peaks in 10x Multiome, with approximately 92% of Flex-M peaks overlapping those detected by 10x Multiome. We first evaluated FRiP using peak sets called independently for each platform. Flex-M showed a higher median per-cell FRiP than 10x Multiome when assessed against their respective peak sets (0.653 versus 0.630; Fig. 2d). Because differences in fragment depth could influence peak calling and FRiP estimates, we next matched cell numbers and fragment counts within donor-by-cell-type groups and independently re-called peaks for each platform. Flex-M retained a higher FRiP under these matched conditions (0.648 versus 0.

406). Under the same matched conditions, Flex-M also recovered more cell-type-specific pseudobulk peaks than 10x Multiome across the three major cell types (Fig. S6b). We also evaluated FRiP using a pooled common peak set of 130,543 regions generated from both platforms, and Flex-M again exhibited higher FRiP (0.807 versus 0.631). Using an independent ENCODE cCRE reference (ENCODE Project Consortium, 2020; Moore et al., 2026), we again observed higher FRiP in Flex-M than in 10x Multiome (0.909 versus 0.809). Flex-M also showed a higher median fraction of Tn5 insertion sites overlapping the pooled common peaks (0.769 versus 0.598) and ENCODE cCREs (0.783 versus 0.667).

To determine which regulatory elements contributed to the higher cCRE-associated FRiP in Flex-M, we examined the distribution of ATAC fragments across ENCODE cCRE classes in three abundant PBMC populations (T cells, monocytes and NK/ILC cells). Flex-M showed a higher proportion of promoter-associated fragments while maintaining broadly comparable representation of enhancer-associated regions, with fewer fragments falling outside annotated cCREs than in 10x Multiome (Fig. 2e). To examine whether this enrichment was influenced by fragment length, we further analyzed the distribution of fragments across regulatory elements within different fragment-length classes. Even among longer fragments, Flex-M retained a higher proportion of promoter-associated fragments and a lower proportion of fragments outside annotated cCREs (Fig. S6c). Flex-M also exhibited higher fragment density enrichment at promoter- and enhancer-associated regions relative to matched genomic backgrounds (Fig. S6d). Among independently called platform-specific peaks, median MACS3-defined fold enrichment was higher for Flex-M than for 10x Multiome (Fig. 2f). Together, these results indicate that Flex-M fragments are more concentrated within accessible regulatory regions.

Finally, we assessed whether Flex-M captures cell-type-associated chromatin accessibility patterns. Pseudobulk accessibility profiles from Flex-M and 10x Multiome showed high Pearson correlations in T cells, monocytes and NK/ILC cells (0.942, 0.923 and 0.894, respectively; Fig. 2g). Lower correlations in less abundant cell types may reflect the combined effects of fewer cells and lower ATAC fragment counts. These results support the use of Flex-M for joint RNA and chromatin accessibility analysis at the cell-type level.

### Cell-type accessibility profiles reveal lineage signals and prioritize candidate regions

We next examined whether Flex-M captures known lineage-associated chromatin accessibility signatures. We first generated cell-type-specific pseudobulk accessibility profiles at representative PBMC marker loci, including *CD3D*, *S100A8* and *PRF1*, associated with T cells, monocytes and NK/ILC cells, respectively (Hao et al., 2021). Both Flex-M and 10x Multiome showed preferential accessibility at these loci in their corresponding cell types (Fig. 3a), consistent with the established biological identities of these populations.

**Figure 3.**
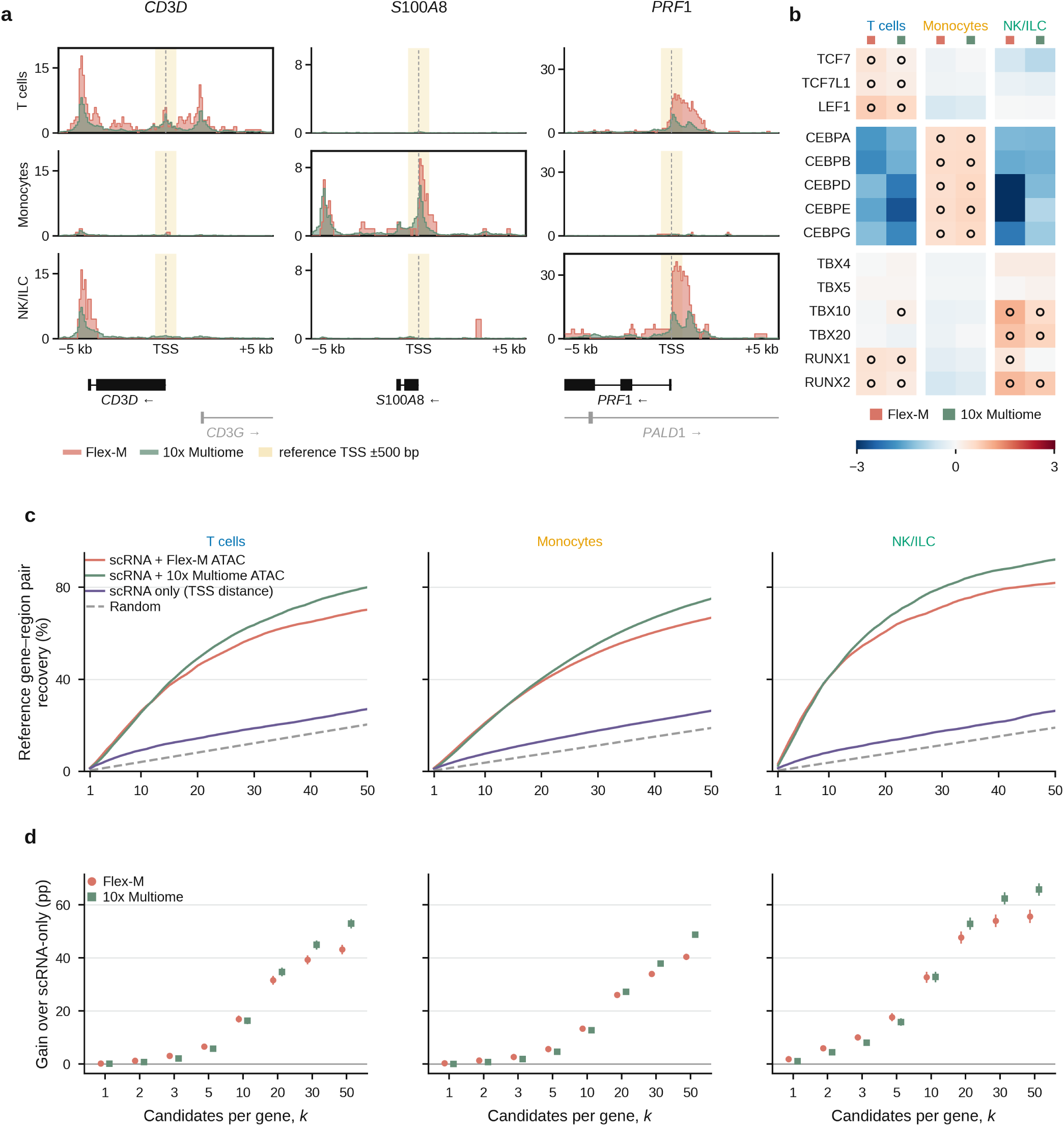
Cell-type-associated chromatin patterns and regulatory candidate prioritization. (a) Representative cell-type pseudobulk accessibility profiles at established PBMC marker loci, *CD3D*, *S100A8* and *PRF1*, associated with T cells, monocytes and NK/ILC cells, respectively (Hao et al., 2021). Tracks display fragments per million (FPM) in 80-bp bins over TSS ±5 kb, normalized to genome-wide canonical fragment totals and plotted without smoothing. Donors were pooled; contributing cell counts for Flex-M and 10x Multiome were 3,972 and 6,234 (T cells), 2,560 and 2,864 (monocytes), and 1,326 and 1,640 (NK/ILC), respectively. Flex-M and 10x Multiome share a vertical scale within each gene; scales differ across gene columns (*CD3D* 0–15, *S100A8* 0–8 and *PRF1* 0–30 FPM). Yellow shading denotes TSS-centered reference windows, while outlined panels indicate the expected cell type. (b) TF motif enrichment in cell- and fragment-depth-matched Flex-M and 10x Multiome profiles (7,863 cells and 2,986,509 fragments per platform). Heatmap colors represent log₂ motif fold enrichment. Open circles indicate reference-associated pairs with positive enrichment and BH-adjusted *P* values below 0.05. Fourteen TF motifs corresponding to 20 reference-associated TF–cell-type pairs from Jin et al. (2025) are shown, of which 14 pairs were recovered in each platform. Foreground region counts for Flex-M and 10x Multiome were 11,087 and 11,932 (T cells), 26,769 and 23,400 (monocytes), and 2,711 and 2,887 (NK/ILC); platform-specific background sets contained 44,194 and 40,866 regions, respectively. (c) Proportion of reference-supported gene–region pairs recovered when selecting k candidate ENCODE cCREs per gene (k = 1–50) for Flex-M ATAC, 10x Multiome ATAC, RNA-only (TSS-distance) prioritization and a random baseline, analyzed separately for T cells, monocytes and NK/ILC. Reference pairs numbered 9,166 for 2,609 genes (T cells), 73,713 for 4,367 genes (monocytes), and 4,376 for 1,364 genes (NK/ILC). (d) Improvement over RNA-only (TSS-distance) candidate prioritization at the indicated values of *k*, displayed as percentage points; error bars show 95% percentile intervals from 2,000 paired gene-level bootstrap resamples, with points representing bootstrap means.

To determine whether these accessibility patterns extended beyond individual marker loci, we identified cell-type marker regions and assessed TF motif enrichment across the genome. For direct comparison, cell numbers and ATAC fragment counts were matched between Flex-M and 10x Multiome. We examined representative lineage-associated TF motifs previously reported in an independent PBMC scATAC-seq study (Jin et al., 2025). Both platforms showed enrichment of TCF/LEF motifs in T cells, C/EBP motifs in monocytes, RUNX motifs in T cells, and T-box and RUNX motifs in NK/ILC cells (Fig. 3b). Of the 20 reference-associated TF–cell-type pairs examined, 14 were recovered by each platform. These results demonstrate that Flex-M captures lineage-associated regulatory signatures at both individual loci and the genome-wide level.

RNA-only profiling allows the identification of cell-type-associated genes but provides limited information for identifying their potential regulatory regions. We therefore examined whether incorporating ATAC information improves the prioritization of these regions. Using ENCODE cCREs within ±100 kb of each gene’s annotated TSSs as candidate regions, we defined reference-supported regions based on their overlap with published cell-type-specific marker peaks from Jin et al. (2025). For each gene, candidate regions were prioritized according to their chromatin accessibility in the corresponding cell type using Flex-M or 10x Multiome. For comparison, the RNA-only baseline prioritized candidate regions closest to the TSS. We then assessed how effectively each approach recovered reference-supported gene–region pairs.

Flex-M and 10x Multiome showed broadly comparable recovery of reference-supported gene–region pairs when relatively few candidates were selected per gene. As more candidates were considered, 10x Multiome achieved higher recovery (Fig. 3c). Both platforms improved candidate recovery over the RNA-only baseline (Fig. 3d), demonstrating the value of incorporating chromatin accessibility information into regulatory candidate prioritization.

To illustrate how this approach could guide the selection of candidate regions for follow-up studies, we examined representative regulatory candidates near *CAMK4* and *CCR2*. Both Flex-M and 10x Multiome showed preferential accessibility at these regions in T cells and monocytes, respectively, consistent with the independent reference (Jin et al., 2025; Fig. S7a, b). These examples highlight the utility of Flex-M for identifying cell-type-associated regulatory candidates for subsequent experimental investigation.

## Discussion

Flex-M extends the GEM-X Flex v2 workflow to paired RNA and chromatin accessibility profiling while preserving sample identity across both modalities. By independently labeling RNA and chromatin with sample-specific barcodes before droplet partitioning, the assay combines sample-level multiplexing with a shared cell barcode for multimodal measurements. This strategy achieved highly concordant donor assignments and enabled donor-resolved profiles to be recovered from droplets containing multiple nuclei from different samples, increasing the usable dataset by approximately 5.5%. This gain could be greater at higher cell loading densities, which would increase the number of multiplets, or when more samples are pooled, which would increase the proportion of multiplets that can potentially be resolved through independent sample indexing. Independent sample indexing also offers a potential advantage for experimental designs involving multiple conditions from the same donor, where genotype alone cannot distinguish sample origin. Thus, Flex-M provides a means of incorporating chromatin accessibility profiling into a fixed-RNA workflow without sacrificing its sample-indexing capabilities.

Beyond the benefits of independent sample indexing, Flex-M may offer additional flexibility in sample handling. The GEM-X Flex v2 workflow allows fixed nuclei to be stored for later processing (10x Genomics, 2025b). Because tagmentation is performed prior to fixation in Flex-M, ATAC-tagmented nuclei could potentially be stored and processed together with samples collected at different times, although the preservation of ATAC library quality during storage remains to be tested.

A notable feature of Flex-M is the preferential recovery of fragments from accessible regulatory regions despite its substantially lower ATAC fragment yield. Because tagmentation precedes fixation in Flex-M, extensive protein–DNA crosslinking during subsequent fixation with 4% formaldehyde may restrict access to tagmented DNA ends and reduce ligation efficiency. We initially hypothesized that shorter fragments originating from accessible chromatin might be more readily recovered following fixation, thereby contributing to the observed promoter enrichment.

However, Flex-M also recovered substantial numbers of longer fragments, and the higher proportion of promoter-associated fragments persisted in the mononucleosomal and dinucleosomal classes. Thus, preferential recovery of short fragments alone cannot fully explain the observed promoter enrichment. Flex-M also exhibited higher fragment density enrichment at promoter- and enhancer-associated regulatory elements relative to matched genomic backgrounds, with fewer fragments falling outside annotated cCREs. Although this enrichment did not fully compensate for the lower overall coverage, it provides an informative accessibility signal from relatively few fragments. Further optimization of fixation and post-fixation conditions could improve ATAC library complexity while preserving RNA detection.

A key strength of Flex-M is its ability to combine robust RNA profiling with informative chromatin accessibility measurements. Flex-M achieved higher RNA UMI yields than 10x Multiome while preserving transcriptional profiles comparable to those of native Flex. Flex-M also recovered cell-type-specific accessibility patterns and lineage-associated TF motif enrichment. These findings highlight the utility of Flex-M for studying transcriptional and regulatory landscapes at the cell-type level.

For studies primarily centered on RNA profiling, the additional chromatin accessibility information provided by Flex-M offers an opportunity to extend the analysis beyond gene expression. Incorporating ATAC information improved the prioritization of candidate regulatory regions compared with RNA-only analysis.

An important advantage of Flex-M is its cost-effectiveness. The additional reagents required for ATAC profiling increase the library preparation cost of native Flex by only approximately 2%. At the same ATAC sequencing depth, the estimated cost per target cell was approximately 54% and 82% lower than that of 10x Multiome with and without genotype-based pooling, respectively (Supplementary Table S2). These features make Flex-M particularly attractive for large-scale studies involving multiple biological samples or experimental conditions.

Several aspects of Flex-M warrant further development. The present study was limited to four PBMC donors and one experimental preparation per platform, and its performance across additional tissues, sample types and independent preparations remains to be established. The usable cell yield in the present experiment was below the intended target, partly owing to incomplete droplet recovery and nuclei aggregation. To prioritize profile purity, we applied a stringent doublet-filtering threshold, which further reduced the number of retained profiles. Further optimization of nuclei preparation and droplet generation may improve usable cell yield. Sequencing saturation analysis indicated that ATAC fragment yield was primarily limited by library complexity rather than sequencing depth. Further improvements in library complexity would expand opportunities for higher-resolution single-cell analysis, particularly in rare cell populations.

Overall, Flex-M provides an experimentally straightforward and cost-effective approach for joint RNA and chromatin accessibility profiling while retaining the benefits of sample multiplexing inherent to the Flex workflow. The resulting RNA–ATAC profiles enable the characterization of biologically meaningful transcriptional and regulatory patterns at the cell-type level.

## Acknowledgments

This research was supported by the Basic Science Research Program through the National Research Foundation of Korea (NRF), funded by the Ministry of Education, Republic of Korea (RS-2020-NR049600), and by a Korea Basic Science Institute (National Research Facilities and Equipment Center) grant funded by the Ministry of Education (RS-2021-NF000547). This work was also supported by NRF grants funded by the Ministry of Science and ICT (MSIT), Republic of Korea (RS-2022-NR067309), and by the Ministry of Education through the NRF (RS-2024-00463043), an NRF grant (RS-2024-00357094), and a grant of the Korea Health Technology R&D Project through the Korea Health Industry Development Institute (KHIDI), funded by the Ministry of Health and Welfare, Republic of Korea (RS-2025-02263091).

We thank members of the Genomic Medicine Institute for laboratory and computational support.

## Author Contributions

M.C.J.: Investigation, Formal analysis, Writing – original draft, Writing – review & editing. K. P.: Investigation, Formal analysis, Writing – review & editing. K.J.N.: Resources. Y.T.K.: Supervision. J.-I.K.: Supervision. J.C.: Formal analysis, Writing – review & editing.

## Conflict of Interest

K.J.N. is affiliated with Portrai, Inc. This affiliation is unrelated to the present study, and Portrai, Inc. had no role in the research. The authors declare no competing interests.

## Supplementary material

Supplementary material accompanying this manuscript comprises Supplementary Methods, Supplementary Table S1 (custom oligonucleotide sequences and donor-specific sample-index assignments), Supplementary Table S2 (estimated costs), and Supplementary Figures S1–S7 with legends.

## Data and code availability

Raw sequencing data and processed single-cell RNA and ATAC data from Flex-M, native Flex and 10x Multiome will be deposited in the National Center for Biotechnology Information (NCBI) Gene Expression Omnibus (GEO). Accession numbers are pending. Planned processed files include RNA count matrices, ATAC fragment and peak-count matrices, peak-coordinate files, and barcode-level metadata linking donor assignments, modality, cell type and QC status. Final figure source values, analysis conditions and code will be made available with the paper. The independent reference marker peaks were obtained from Supplementary Data 2 of Jin et al. (2025).

Scripts for demultiplexing, filtering, RNA and ATAC processing, benchmarking, regulatory candidate prioritization and figure generation will be archived in a public repository with a versioned release at publication.

## Declaration of generative AI and AI-assisted technologies in the manuscript preparation process

During the preparation of this work, the authors used ChatGPT (OpenAI) and Claude (Anthropic) to assist with manuscript preparation, editing and review. Claude was also used to assist with computational analysis and code review. After using these tools, the authors reviewed and edited the content as needed and took full responsibility for the content of the published article.

## Notes

### Competing Interest Statement

The authors have declared no competing interest.

## References

The 1000 Genomes Project Consortium (2015). A global reference for human genetic variation. Nature 526, 68–74. 10.1038/nature15393.

10x Genomics (2022). Chromium Next GEM Single Cell Multiome ATAC + Gene Expression User Guide. Document CG000338, Rev F.

10x Genomics (2025a). GEM-X Flex v2—Gene Expression User Guide. Document CG000834, Rev B.

10x Genomics (2025b). Plate-based Sample Fixation for GEM-X Flex v2. Demonstrated Protocol CG000833, Rev A.

10x Genomics (2025c). Nuclei Isolation for Single Cell Multiome ATAC + Gene Expression Sequencing. Demonstrated Protocol CG000365, Rev D.

Büttner, M., Miao, Z., Wolf, F.A., Teichmann, S.A., and Theis, F.J. (2019). A test metric for assessing single-cell RNA-seq batch correction. Nat. Methods 16, 43–49. 10.1038/s41592-018-0254-1.

Conrad, D.N., Phong, K.T., Korotkevich, E., McGinnis, C.S., Zhu, Q., Chow, E.D., and Gartner, Z.J. (2025). Reducing batch effects in single cell chromatin accessibility measurements by pooled transposition with MULTI-ATAC. bioRxiv [Preprint]. 10.1101/2025.02.14.638353.

De Rop, F.V., Hulselmans, G., Flerin, C., Soler-Vila, P., Rafels, A., Christiaens, V., Bravo González-Blas, C., Marchese, D., Caratù, G., Poovathingal, S., et al. (2024). Systematic benchmarking of single-cell ATAC-sequencing protocols. Nat. Biotechnol. 42, 916–926. 10.1038/s41587-023-01881-x.

Di Tommaso, P., Chatzou, M., Floden, E.W., Prieto Barja, P., Palumbo, E., and Notredame, C. (2017). Nextflow enables reproducible computational workflows. Nat. Biotechnol. 35, 316–319. 10.1038/nbt.3820.

Domínguez Conde, C., Xu, C., Jarvis, L.B., Rainbow, D.B., Wells, S.B., Gomes, T., Howlett, S.K., Suchanek, O., Polanski, K., King, H.W., et al. (2022). Cross-tissue immune cell analysis reveals tissue-specific features in humans. Science 376, eabl5197. 10.1126/science.abl5197.

ENCODE Project Consortium, Moore, J.E., Purcaro, M.J., Pratt, H.E., Epstein, C.B., Shoresh, N., Adrian, J., Kawli, T., Davis, C.A., Dobin, A., et al. (2020). Expanded encyclopaedias of DNA elements in the human and mouse genomes. Nature 583, 699–710. 10.1038/s41586-020-2493-4.

Gayoso, A., Lopez, R., Xing, G., Boyeau, P., Valiollah Pour Amiri, V., Hong, J., Wu, K., Jayasuriya, M., Mehlman, E., Langevin, M., et al. (2022). A Python library for probabilistic analysis of single-cell omics data. Nat. Biotechnol. 40, 163–166. 10.1038/s41587-021-01206-w.

Granja, J.M., Corces, M.R., Pierce, S.E., Bagdatli, S.T., Choudhry, H., Chang, H.Y., and Greenleaf, W.J. (2021). ArchR is a scalable software package for integrative single-cell chromatin accessibility analysis. Nat. Genet. 53, 403–411. 10.1038/s41588-021-00790-6.

Hafemeister, C., and Satija, R. (n.d.). Multiplexing cost calculator. Satija Lab. https://satijalab.org/costpercell/ (accessed 1 December 2026).

Hao, Y., Hao, S., Andersen-Nissen, E., Mauck, W.M., 3rd, Zheng, S., Butler, A., Lee, M.J., Wilk, A.J., Darby, C., Zager, M., et al. (2021). Integrated analysis of multimodal single-cell data. Cell 184, 3573–3587.e29. 10.1016/j.cell.2021.04.048.

Huang, X., and Huang, Y. (2021). Cellsnp-lite: an efficient tool for genotyping single cells. Bioinformatics 37, 4569–4571. 10.1093/bioinformatics/btab358.

Huang, Y., McCarthy, D.J., and Stegle, O. (2019). Vireo: Bayesian demultiplexing of pooled single-cell RNA-seq data without genotype reference. Genome Biol. 20, 273. 10.1186/s13059-019-1865-2.

Jin, W., Ma, J., Rong, L., Huang, S., Li, T., Jin, G., and Zhou, Z. (2025). Semi-automated IT-scATAC-seq profiles cell-specific chromatin accessibility in differentiation and peripheral blood populations. Nat. Commun. 16, 2635. 10.1038/s41467-025-57931-2.

Kang, H.M., Subramaniam, M., Targ, S., Nguyen, M., Maliskova, L., McCarthy, E., Wan, E., Wong, S., Byrnes, L., Lanata, C.M., et al. (2018). Multiplexed droplet single-cell RNA-sequencing using natural genetic variation. Nat. Biotechnol. 36, 89–94. 10.1038/nbt.4042.

Korsunsky, I., Millard, N., Fan, J., Slowikowski, K., Zhang, F., Wei, K., Baglaenko, Y., Brenner, M., Loh, P.-R., and Raychaudhuri, S. (2019). Fast, sensitive and accurate integration of single-cell data with Harmony. Nat. Methods 16, 1289–1296. 10.1038/s41592-019-0619-0.

Li, H., Handsaker, B., Wysoker, A., Fennell, T., Ruan, J., Homer, N., Marth, G., Abecasis, G., Durbin, R., and 1000 Genome Project Data Processing Subgroup (2009). The Sequence Alignment/Map format and SAMtools. Bioinformatics 25, 2078–2079. 10.1093/bioinformatics/btp352.

Li, H. (2013). Aligning sequence reads, clone sequences and assembly contigs with BWA-MEM. arXiv:1303.3997 [q-bio.GN]. https://arxiv.org/abs/1303.3997.

Li, Z., and Haydar, T.F. (2024). MuMu: a sample multiplexing protocol for droplet-based simultaneous single nuclei RNA- and ATAC-seq systems. bioRxiv [Preprint]. 10.1101/2024.11.27.625728.

Lobato-Moreno, S., Yildiz, U., Claringbould, A., Servaas, N.H., Vlachou, E.P., Arnold, C., Bauersachs, H.G., Campos-Fornés, V., Kim, M., Berest, I., et al. (2025). Single-cell ultra-high-throughput multiplexed chromatin and RNA profiling reveals gene regulatory dynamics. Nat. Methods 22, 1213–1225. 10.1038/s41592-025-02700-8.

Lopez, R., Regier, J., Cole, M.B., Jordan, M.I., and Yosef, N. (2018). Deep generative modeling for single-cell transcriptomics. Nat. Methods 15, 1053–1058. 10.1038/s41592-018-0229-2.

Martin, M. (2011). Cutadapt removes adapter sequences from high-throughput sequencing reads. EMBnet.journal 17, 10–12. 10.14806/ej.17.1.200.

Moore, J.E., Pratt, H.E., Fan, K., Phalke, N., Fisher, J., Elhajjajy, S.I., Andrews, G., Gao, M., Shedd, N., Fu, Y., et al. (2026). An expanded registry of candidate cis-regulatory elements. Nature. 10.1038/s41586-025-09909-9.

Stuart, T., Butler, A., Hoffman, P., Hafemeister, C., Papalexi, E., Mauck, W.M., 3rd, Hao, Y., Stoeckius, M., Smibert, P., and Satija, R. (2019). Comprehensive integration of single-cell data. Cell 177, 1888–1902.e21. 10.1016/j.cell.2019.05.031.

Wang, K., Xiao, Z., Yan, Y., Ye, R., Hu, M., Bai, S., Sei, E., Qiao, Y., Chen, H., Lim, B., et al. (2021). Simple oligonucleotide-based multiplexing of single-cell chromatin accessibility. Mol. Cell 81, 4319–4332.e10. 10.1016/j.molcel.2021.09.026.

Wang, T., Roach, M.J., Harvey, K., Escudero Morlanes, J., Kiedik, B., Al-Eryani, G., Greenwald, A., Kalavros, N., Segato Dezem, F., Ma, Y., et al. (2024). snPATHO-seq, a versatile FFPE single-nucleus RNA sequencing method to unlock pathology archives. Commun. Biol. 7, 1340. 10.1038/s42003-024-07043-2.

Weirauch, M.T., Yang, A., Albu, M., Cote, A.G., Montenegro-Montero, A., Drewe, P., Najafabadi, H.S., Lambert, S.A., Mann, I., Cook, K., et al. (2014). Determination and inference of eukaryotic transcription factor sequence specificity. Cell 158, 1431–1443. 10.1016/j.cell.2014.08.009.

Wolf, F.A., Angerer, P., and Theis, F.J. (2018). SCANPY: large-scale single-cell gene expression data analysis. Genome Biol. 19, 15. 10.1186/s13059-017-1382-0.

Wolock, S.L., Lopez, R., and Klein, A.M. (2019). Scrublet: Computational Identification of Cell Doublets in Single-Cell Transcriptomic Data. Cell Syst. 8, 281–291.e9. 10.1016/j.cels.2018.11.005.

Xie, Y., Zhu, C., Wang, Z., Tastemel, M., Chang, L., Li, Y.E., and Ren, B. (2023). Droplet-based single-cell joint profiling of histone modifications and transcriptomes. Nat. Struct. Mol. Biol. 30, 1428–1433. 10.1038/s41594-023-01060-1.

Zhang, K., Zemke, N.R., Armand, E.J., and Ren, B. (2024). A fast, scalable and versatile tool for analysis of single-cell omics data. Nat. Methods 21, 217–227. 10.1038/s41592-023-02139-9.

Zhang, Y., Liu, T., Meyer, C.A., Eeckhoute, J., Johnson, D.S., Bernstein, B.E., Nusbaum, C., Myers, R.M., Brown, M., Li, W., et al. (2008). Model-based analysis of ChIP-Seq (MACS). Genome Biol. 9, R137. 10.1186/gb-2008-9-9-r137.

