## Supplementary Information for "Flex-M enables sample-multiplexed single-cell RNA and ATAC profiling"

### Supplementary Methods

#### Experimental procedures

##### Tn5 Transposome Assembly

Equimolar amounts (2.7 µl each at 100 µM) of iTn5_ME-top and iTn5_ME_pCS1 oligonucleotides, and of iTn5_TR2 and ME-bottom oligonucleotides (Macrogen), were annealed in 0.6 µl of annealing buffer [50 mM Tris–HCl pH 7.5 (DyneBio, CBT3175), 250 mM NaCl (Sigma-Aldrich, S5150-1L), and 5 mM ethylenediaminetetraacetic acid (EDTA) (Invitrogen, 15575020)]. Annealing was performed by heating to 98 °C for 3 min followed by cooling to 16 °C at –0.1 °C/s. The two annealed duplexes (6 µl each, 45 µM) were pooled at equal volumes and diluted with nuclease-free water (Invitrogen, AM9937) to a final concentration of 20 µM. A total of 3 µl of diluted adapter duplex stock was assembled with 1.5 µl of Tn5 transposase (Diagenode, C01070010-20), 11 µl coupling buffer [50 mM Tris–HCl pH 7.5, 100 mM NaCl, 0.1 mM EDTA, 1 mM dithiothreitol (DTT) (Thermo Scientific, R0862), 0.1% Triton X-100 (Sigma-Aldrich, 93443), and 50% glycerol (Invitrogen, 15514011)], and 4.5 µl nuclease-free water to a final Tn5 dimer concentration of 0.682 µM. The reaction was incubated for 60 min at room temperature (22–25 °C). Assembled transposomes were aliquoted and stored at –20 °C for up to 6 months. Donor-specific s5/s7 index pairs and corresponding GEM-X Flex v2 RNA sample barcode identifiers are listed in Supplementary Table S1.

##### Sample Preparation

Human peripheral blood mononuclear cells (PBMCs) were obtained from Seoul National University Hospital with informed consent and approval from the Institutional Review Board (IRB No. 2404-054-1528). Cryovials were removed from storage and thawed in a 37 °C water bath for 1–2 min until nearly thawed. Thawed cells were transferred to a 50-ml conical tube. The cryovial was rinsed with 1 ml of pre-warmed medium [RPMI 1640 (Gibco, 11875093) + 10% fetal bovine serum (FBS) (Gibco, 16000044)], which was then added dropwise to the 50-ml conical tube while gently shaking the tube on a thermomixer at 300 rpm and 37 °C. Pre-warmed medium was gradually added at approximately 1-min intervals until a final volume of 10 ml was reached. Cells were centrifuged at 300 × g for 5 min at room temperature. The supernatant was removed without disrupting the cell pellet, and cells were resuspended in 1 ml of phosphate-buffered saline (PBS) supplemented with 0.04% bovine serum albumin (BSA) [1× PBS (DyneBio, CBT3001) + 0.04% BSA (Sigma-Aldrich, A9418)]. The cells were centrifuged again at 300 × g for 5 min and resuspended in 1 ml of PBS + 0.04% BSA. The cell suspension was passed through a 40 µm Flowmi Cell Strainer (Bel-Art, 10032-802). The cell concentration and viability were determined using acridine orange/propidium iodide (AO/PI) staining (Invitrogen, A49905) on a Cellometer Ascend Automated Cell Counter (Revvity, CMT-ASD).

##### Nuclei Isolation

PBMC nuclei were isolated according to the manufacturer’s protocol (10x Genomics, 2025c). Approximately 1 million cells were pelleted and directly subjected to lysis. Cells were resuspended in 100 µl of ice-cold lysis buffer [10 mM Tris-HCl pH 7.5, 10 mM NaCl, 3 mM $MgCl_2$ (Invitrogen, AM9530G), 0.1% NP-40 (Thermo Scientific, 85124), 0.1% Tween-20 (Sigma-Aldrich, 11332465001), 0.01% digitonin (Merck, 300410), 1% BSA, 1 mM DTT, and 1 U/µl RiboLock RNase Inhibitor (Thermo Fisher Scientific, EO0384)] and incubated on ice for 3 min. The lysis was quenched by adding 1 ml of chilled wash buffer [10 mM Tris-HCl, 10 mM NaCl, 3 mM $MgCl_2$, 1% BSA, 0.1% Tween-20, 1 mM DTT, and 1 U/µl RiboLock RNase Inhibitor]. Nuclei were pelleted at 500 × g for 5 min at 4 °C, washed twice with wash buffer, and finally filtered through a 40 µm Flowmi Cell Strainer. The concentration and quality of the isolated nuclei were determined using AO/PI staining on a Cellometer Ascend Automated Cell Counter (Revvity, CMT-ASD) prior to downstream library preparation.

##### In situ ATAC Tagmentation

Approximately 100,000 PBMC nuclei per sample were used for in situ tagmentation as part of the assay for transposase-accessible chromatin (ATAC). Nuclei were split into two reactions, each containing approximately 50,000 nuclei in 50 µl tagmentation mix [10 mM Tris-HCl pH 7.5, 5 mM $MgCl_2$, 10% dimethylformamide (DMF) (Sigma-Aldrich, D4551), 0.1% Tween-20, 0.01% digitonin, 1 U/µl RiboLock RNase Inhibitor, and 20 nM barcoded Tn5 transposome]. Tagmentation reactions were incubated at 37 °C for 30 min with shaking at 1000 rpm. Tagmentation was terminated by adding 2.63 µl of 0.5 M EDTA to each reaction. The two reactions from each sample were then pooled into a single tube and washed twice with 200 µl of PBS + 0.04% BSA supplemented with RiboLock RNase Inhibitor. After the final wash, the supernatant was carefully removed without disturbing the nuclei pellet.

#### Fixation and Probe Hybridization

Following in situ ATAC tagmentation and washing, nuclei were fixed according to the 10x Genomics Plate-based Sample Fixation for GEM-X Flex v2 protocol with minor modifications (10x Genomics, 2025b). Fixation Buffer B was freshly prepared as a 1.1× volume by combining 87.1 µl nuclease-free water, 11.0 µl Conc. Fix & Perm Buffer B (10x Genomics, PN-2001301), and 11.9 µl 37% formaldehyde (Fisher BioReagents, BP531-500) per sample. Quenching Buffer B was freshly prepared as a 1.1× volume by combining 192.5 µl nuclease-free water and 27.5 µl Conc. Quench Buffer B (10x Genomics, PN-2001300) per sample and maintained at 4 °C until use. Subsequently, 100 µl room-temperature Fixation Buffer B was added to the nuclei pellet and mixed by pipetting 5 times. Samples were incubated for 16–24 h at 4 °C without agitation. After fixation, 200 µl room-temperature Additive C (10x Genomics, PN-2001332) was added directly to the sample in Fixation Buffer B and mixed by pipetting 5 times. Samples were centrifuged at 850 × g for 5 min at room temperature, and the supernatant was removed without disturbing the pellet. The fixed nuclei pellet was resuspended in 200 µl chilled Quenching Buffer B, mixed by pipetting 5 times, and kept on ice. Fixed nuclei concentration was determined using AO/PI staining on a Cellometer Ascend Automated Cell Counter (Revvity, CMT-ASD). Fixed, ATAC-tagmented nuclei were processed using the GEM-X Flex Human Transcriptome Probe Kit v2 according to the GEM-X Flex v2 Gene Expression protocol (10x Genomics, 2025a). Probe hybridization was performed overnight at 42 °C, followed by sample barcode hybridization and post-hybridization washing according to Steps 1–3 of the protocol. Four samples were multiplexed in a single droplet reaction using distinct GEM-X Flex v2 sample barcodes.

#### Droplet Generation and Preamplification

Droplet generation and barcoding were performed using the GEM-X Flex v2 Gene Expression Reagent Kits according to the manufacturer’s protocol (10x Genomics, 2025a). A total of 116,000 nuclei were loaded to target recovery of approximately 80,000 nuclei. Droplet incubation was performed using the manufacturer-recommended thermal program. Following droplet recovery, preamplification was performed according to Step 5.2 of the protocol with the addition of 0.5 µl of 100 µM ATAC pTR2 primer (Macrogen). Preamplified products were purified using SPRIselect beads (Beckman Coulter, B23317) as described in Step 5.3 of the protocol. DNA was eluted in 40 µl of EB buffer (Qiagen, 19086) and divided equally for ATAC and RNA library construction.

#### ATAC Library Construction

The ATAC library was generated from 20 µl of the cleaned-up preamplified product. Initial polymerase chain reaction (PCR) was performed in a 100 µl reaction using indexed P5 and indexed P7 primers (Macrogen) under the following conditions: 98 °C for 45 s; 5 cycles of 98 °C for 20 s, 67 °C for 30 s, and 72 °C for 20 s; final extension at 72 °C for 1 min; hold at 4 °C. To determine the optimal number of additional amplification cycles, 5 µl of the initial PCR product was combined with 15 µl of quantitative PCR (qPCR) mix containing 1× NEBNext Ultra II Q5 Master Mix (NEB, M0544L), 0.5 µM P5 primer, 0.5 µM P7 primer, and 1× SYBR Gold Nucleic Acid Gel Stain (Invitrogen, S11494) and amplified for 30 cycles (98 °C for 20 s, 67 °C for 30 s, and 72 °C for 20 s). The number of additional endpoint PCR cycles was determined from the quantification cycle (Cq) value. Following additional amplification, the final ATAC library was purified using 0.45×–0.9× double-sided solid-phase reversible immobilization (SPRI) bead size selection and eluted in EB buffer.

##### RNA Library Construction

The RNA library was generated from the remaining 20 µl of cleaned-up preamplified product according to Step 6 of the GEM-X Flex v2 Gene Expression protocol. Briefly, GEM-X Flex v2 gene expression libraries were constructed by sample index PCR, followed by SPRIselect-based size selection and post-library construction quality control as recommended by the manufacturer.

##### Library Quality Control (QC) and Sequencing

Final libraries were quantified using a Qubit 3.0 fluorometer (Thermo Scientific, Q33216), and fragment size distributions were assessed using an Agilent 2100 Bioanalyzer (Agilent Technologies, USA) with the High Sensitivity DNA kit (Agilent Technologies, 5067-4626) at the Genomic Medicine Institute Research Service Center. RNA and ATAC libraries were sequenced on a NovaSeq X Plus platform (Illumina) using 150-bp paired-end reads with 10-bp i5 and i7 indices. RNA reads were trimmed to 54 bp for Read 1 and 50 bp for Read 2 before downstream processing.

##### Native Flex and 10x Multiome Library Preparation

For the three shared donors, native Flex and 10x Multiome libraries were prepared from the same nuclei preparations, whereas Flex-M libraries were prepared separately from cryopreserved PBMC aliquots from the same donors. Native Flex libraries were prepared from three donors (020, 021 and 026) using the GEM-X Flex v2 Gene Expression workflow according to the manufacturer’s protocol (10x Genomics, 2025a). 10x Multiome libraries were prepared from all four donors (020, 021, 025 and 026) using the Chromium Single Cell Multiome ATAC + Gene Expression workflow according to the manufacturer’s protocol (10x Genomics, 2022).

#### Computational procedures

##### Flex-M RNA and ATAC read processing

RNA reads from both sequencing rounds were processed in a single Cell Ranger multi run using the Chromium Human Transcriptome Probe Set v2.0.0. Sample-specific filtered feature-barcode matrices were used for downstream analysis.

Flex-M ATAC processing used a Nextflow workflow (Di Tommaso et al., 2017) adapted from PUMATAC (De Rop et al., 2024). For ATAC reads, the 16-bp cell barcode and 12-bp unique molecular identifier (UMI) were extracted from Read 1. Cell barcodes were corrected against the 737K-flex-v2 barcode allowlist, allowing a unique single-nucleotide substitution. The pCS1 sequence was identified allowing one mismatch, and the adjacent 8-bp s5 and 10-bp s7 indices were extracted from Read 1 and Read 2, respectively. Both indices were required to uniquely identify the same sample, allowing up to one mismatch per index.

Mosaic-end and adapter sequences were removed using Cutadapt v5.2 (Martin, 2011), with a minimum adapter overlap of 10 bp, a maximum error rate of 2/19 and no indels. Genomic reads were truncated to 50 bp, and read pairs with either mate shorter than 30 bp were discarded.

Reads were aligned separately for each sample and sequencing round using BWA-MEM (Li, 2013). BAM files were processed using SAMtools v1.22.1 (Li et al., 2009) and merged within each sample. Primary, properly paired alignments on the same nuclear primary contig were retained when both mates had mapping quality $\geq 30$ and concordant cell barcodes. Fragment coordinates were adjusted by +4 bp and −5 bp at the left and right ends, respectively. Fragments with identical coordinates and cell barcodes within each sample were collapsed.

Mean sequencing depths were 38,174 and 34,266 read pairs per called barcode for Flex-M RNA and ATAC, respectively, 22,382 for native Flex RNA, and 21,081 and 51,870 for 10x Multiome RNA and ATAC, respectively. Cell Ranger reported RNA sequencing saturation of 71.1% for Flex-M and 64.8% for native Flex, and an RNA duplicate-read fraction of 75.3% for 10x Multiome.

##### Genotype-based demultiplexing of 10x Multiome

Reference-compatible biallelic single-nucleotide polymorphisms (SNPs) from the 1000 Genomes Project Phase 3 panel (The 1000 Genomes Project Consortium, 2015) were used to quantify allele-specific UMI counts from the Cell Ranger ARC gene expression BAM file. SNPs with a minor allele frequency of at least 0.1 and a total count of at least 20 were retained for genotype inference using cellSNP-lite (Huang and Huang, 2021).

Vireo (Huang et al., 2019) was run with four expected donors and doublet detection enabled, without prior donor genotypes. Only singlets with donor assignment probabilities ≥0.9 and coverage of at least 10 SNPs were retained. Doublets and unassigned barcodes were excluded from downstream analysis.

Inferred genotypes were matched to whole-genome sequencing genotypes using SNP concordance. Donor matches required at least 100 shared SNPs, concordance ≥0.7 and a concordance margin ≥0.1 over the next-best donor.

##### RNA quality control and cell-type annotation

RNA quality control metrics were calculated using Scanpy (Wolf et al., 2018). For cell-type annotation using CellTypist (Domínguez Conde et al., 2022), duplicate gene symbols were collapsed by summing raw counts, and expression matrices were normalized to 10,000 counts per cell and log-transformed. The Immune_All_High model was applied without majority voting, and natural killer (NK) cells and innate lymphoid cells (ILCs) were combined into the NK/ILC population.

Scrublet scores (Wolock et al., 2019) were computed separately for each donor within each library, and library-specific raw score thresholds were applied for final cell selection. For native Flex and 10x Multiome, donor-specific estimated doublet rates were also used for rank-based filtering. Additional filtering was performed within donor and cell-type groups containing at least 100 cells. Cells were excluded when their total UMI count exceeded the 99.5th percentile, their log-transformed UMI count exceeded the median by more than three scaled median absolute deviations, and their Scrublet score was within the highest 10% of the group.

For native Flex and 10x Multiome, cells were excluded by a platelet-associated expression filter when the combined expression of *PPBP*, *PF4*, *GP9*, *GP1BB*, *ITGA2B* and *TUBB1* was ≥20 UMIs and ≥0.5% of total UMIs, with at least two detected panel genes and ≥2 combined *PPBP* and *PF4* UMIs.

##### RNA integration and evaluation

Highly variable genes were selected using the Seurat v3 method implemented in Scanpy, accounting for library-specific batch information (Stuart et al., 2019; Wolf et al., 2018). The scVI model (Lopez et al., 2018; Gayoso et al., 2022) used two hidden layers of 128 units, 30 latent dimensions, a dropout rate of 0.1 and a negative binomial likelihood. The model was trained with early stopping based on the validation evidence lower bound. For UMAP visualization, a nearest-neighbor graph was constructed from the 30-dimensional scVI latent representation using Euclidean distance (n_neighbors = 31, including the cell itself; PyNNDescent; random seed 0). UMAP was computed with a minimum distance of 0.3 and random seed 0.

The local inverse Simpson’s index (LISI) was calculated using lisi v1.0 (Korsunsky et al., 2019) with a perplexity of 30. The k-nearest-neighbor batch-effect test (kBET) was calculated using kBET v0.99.6 (Büttner et al., 2019) with k0 = 50, 100 repetitions and a significance threshold of 0.05. Integration metrics were averaged over three sampling seeds. Mixing LISI was normalized as $(\text{median LISI} - 1)/(K - 1)$, where $K$ is the number of labels. kBET acceptance was calculated as one minus the rejection rate, and batch silhouette scores as one minus the mean absolute silhouette width. Cell-type preservation was evaluated using normalized cell-type LISI and cell-type agreement among the 30 nearest neighbors. All metrics were expressed on a scale from 0 to 1, with higher values indicating better platform or donor mixing, or greater preservation of cell-type identity, as appropriate. Pairwise kBET acceptance (Fig. S4c) was calculated in donor-specific scVI latent spaces within each donor and cell-type group using 50–300 cells per platform and averaged over three sampling seeds (0, 1 and 2).

#### RNA expression benchmarking

For RNA depth matching, cells containing at least 2,000 UMIs within the common probe-panel gene set were retained. Counts were resampled to 2,000 UMIs per cell using a multinomial distribution defined by the observed gene expression proportions.

For pseudobulk comparisons, cell numbers were matched between Flex-M and native Flex within each donor and cell-type group. Raw counts were summed across the three shared donors for each cell type, normalized to counts per million (CPM) and log-transformed. Pearson correlations were calculated between the two platforms using all probe-panel genes and, separately, genes with CPM ≥1 in either platform.

#### ATAC fragment profiles and TSS enrichment

ATAC library duplication was calculated from the proportion of filtered read pairs removed during coordinate- and barcode-based deduplication. Sequencing saturation was assessed by subsampling read pairs before deduplication and comparing the resulting median fragment counts per cell. ATAC duplication was 95.37% in Flex-M and 43.95% in 10x Multiome (using platform-specific passing read pairs); increasing the fraction of reads from 50% to 100% increased median unique fragments per cell from 303 to 336 (10.9%) and from 13,150 to 20,248 (54.0%), respectively, in the saturation analysis. For 10x Multiome, fragment counts in Fig. 2a were obtained from the Cell Ranger ARC fragment file, whereas the saturation analysis used coordinate- and barcode-based deduplication of proper read pairs with mapping quality ≥30 from the ARC BAM file. The full-depth recount yielded a median of 20,248 fragments compared with 20,049 from the ARC fragment file for the same 11,366 cells.

Transcription start site (TSS) enrichment was calculated using ArchR v1.0.3 (Granja et al., 2021) from insertion sites inferred from the canonical fragment endpoints using annotated TSSs in the GRCh38-2024-A ARC reference. TSS enrichment profiles were generated using plotTSSEnrichment with a ±2-kb window, 100-bp distal normalization windows and an 11-bp smoothing window. No additional Tn5 offset correction was applied.

Per-cell TSS enrichment scores were calculated using the native ArchR implementation. The score was calculated as 2 × (central insertion count / 101) / max(flanking insertion count / 100, 0.2), where the default minimum normalization value of 0.2 was applied. ArchR excludes fragments shorter than 10 bp from this calculation.

#### Peak calling and depth matching

Peaks were called using MACS3 v3.0.4 (Zhang et al., 2008) in paired-end mode with the human effective genome size and a $q$-value threshold of 0.05, without model building, additional shifting or additional duplicate filtering. Peak fold enrichment was quantified using the MACS3 narrowPeak signalValue from independently called platform-specific peaks.

Platform-specific peaks were called using fragments from cells with at least 100 unique canonical ATAC fragments. The pooled common peak set was generated by joint peak calling using fragments from 8,232 Flex-M cells and 11,366 10x Multiome cells that met the same threshold, yielding 130,543 peaks.

Cell numbers were matched within each donor and cell-type group by random sampling, followed by downsampling 10x Multiome fragments without replacement to the Flex-M fragment total in each group. Peaks were then called independently for each platform using the matched fragments. The depth-matched FRiP analysis used 7,863 cells and 2,992,900 fragments per platform.

For cell-type-specific peak calling, matched fragments were pooled across donors separately for T cells, monocytes and NK/ILC cells.

#### Regulatory-region overlap and enrichment

The fraction of fragments in peaks (FRiP) was calculated as the proportion of ATAC fragments overlapping the specified interval set by at least 1 bp. Overlapping genomic intervals were merged to avoid counting the same fragment more than once.

To characterize the distribution of ATAC fragments across annotated regulatory elements, fragments were classified using the original candidate cis-regulatory element (cCRE) intervals from the Encyclopedia of DNA Elements (ENCODE) Registry v4 (ENCODE Project Consortium, 2020; Moore et al., 2026; ENCFF420VPZ). A fragment was assigned to a class when its overlap with a corresponding interval was at least 1 bp. If a fragment overlapped multiple classes, it was assigned once according to the priority promoter-like signatures (PLS) > proximal enhancer-like signatures (pELS) > distal enhancer-like signatures (dELS) > other cCREs > outside cCREs.

Using the same ENCODE cCRE intervals and mutually exclusive class assignment, we calculated the distribution of fragments across cCRE classes within nucleosome-free (less than 147 bp), mononucleosomal (147–293 bp) and dinucleosomal (294–500 bp) fragment-length classes.

To compare fragment density at regulatory regions relative to genomic background, separate background interval sets were generated for PLS, pELS and dELS. Candidate intervals were on the same chromosome and had the same width as the target; candidates overlapping any original ENCODE cCRE or any of the 130,543 pooled common peaks were excluded. Candidate starts were sampled on a 10-bp grid, with a minimum distance of 1 kb from chromosome ends. Guanine–cytosine (GC) content was calculated among A/C/G/T bases, requiring at least 80% A/C/G/T content, and the absolute difference in GC fraction between each target and its matched background interval was at most 0.02. Matches were sampled without replacement within each class, chromosome and width stratum. The primary analysis used seed 0, with seeds 1 and 2 used for sensitivity analysis. Unmatched targets (25 PLS, 20 pELS and 2 dELS) were excluded from the foreground. The same background intervals were used for both platforms. Within each class, target and background intervals were merged separately for the genomic coverage denominators, and fragments overlapping the respective interval set by at least 1 bp were counted once. Enrichment was calculated as the ratio of fragment density (fragments per base pair) in the target to that in the matched background. Each class was evaluated independently, allowing a fragment to contribute to more than one class.

#### Pseudobulk accessibility and TF motif enrichment

For pseudobulk accessibility comparisons, each fragment was counted once per overlapping peak in the pooled 130,543-peak set, using a minimum overlap of 1 bp. Counts were aggregated by cell type, normalized to the total number of fragment–peak assignments and transformed using $\log(1 + \mathrm{CPM})$. Pearson correlations between Flex-M and 10x Multiome were calculated across common peaks with nonzero counts in at least one platform for each cell type.

For transcription factor (TF) motif analysis, cell numbers and total fragment counts were matched between Flex-M and 10x Multiome within donor-by-cell-type groups, yielding 7,863 cells and 2,986,509 fragments per platform. This analysis used an independent cell subsample from the depth-matched FRiP analysis (both with seed 0), resulting in the same cell counts per donor and cell type but a different total fragment count. Fragments were assigned to the pooled common set of 130,543 peaks using a minimum overlap of 1 bp, with each fragment counted once per overlapping peak. Cell-type marker regions were identified independently for each platform from seven cell-type pseudobulk profiles using the SnapATAC2 marker_regions function (Zhang et al., 2024) with a *P* value threshold of 0.01. The marker statistic used $\log_2(1 + \mathrm{RPKM})$ values (reads per kilobase per million) standardized across the seven cell types for each peak, with a one-sided normal probability threshold.

Human cisBP motifs (Weirauch et al., 2014) were obtained from the SnapATAC2 motif resource. For each TF, the motif with the highest information content was retained, yielding 1,165 motifs. Motif enrichment was evaluated using hypergeometric tests, with the union of marker regions across all seven cell types within each platform as the background. *P* values were adjusted across all motifs within each platform and cell type using the Benjamini–Hochberg (BH) procedure.

As an external biological reference, we examined representative TF motifs described in the PBMC Results section of Jin et al. (2025): TCF7, TCF7L1 and LEF1 for T cells; CEBPA, CEBPB, CEBPD, CEBPE and CEBPG for monocytes; and TBX4, TBX5, TBX10, TBX20, RUNX1 and RUNX2 for both T cells and NK/ILC cells. Naive and memory T-cell subsets were mapped to the broad T-cell category, and reference NK cells were mapped to NK/ILC. This resulted in 14 unique TF motifs and 20 TF–cell-type pairs. Referenceassociated pairs with positive $\log_2$ fold enrichment and BH-adjusted $P$ values below 0.05 were considered recovered.

Representative loci were selected from established PBMC lineage-associated marker genes described in the Azimuth PBMC reference (Hao et al., 2021; https://azimuth.hubmapconsortium.org/references/human_pbmc/). Among these, *CD3D*, *S100A8* and *PRF1* were chosen to illustrate chromatin accessibility patterns in T cells, monocytes and NK/ILC cells, respectively. Accessibility profiles were generated in 80-bp bins within ±5 kb of the corresponding reference TSS. Fragments contributed one count to each overlapping bin, and counts were normalized to genome-wide canonical fragment totals for the corresponding platform and cell type, pooling all donors. Tracks were plotted without smoothing.

#### Independent PBMC reference processing

Published PBMC marker peaks were obtained from Supplementary Data 2 of Jin et al. (2025). The published peaks satisfied a false discovery rate (FDR) threshold of 0.1 and a $\log_2$ fold change greater than 1. Coordinates were converted from 1-based inclusive intervals to 0-based half-open BED intervals.

Marker peaks from CD4 naive, CD4 memory, CD8 naive and CD8 memory T cells were combined into the T-cell reference set. CD14 and CD16 monocyte peaks were combined into the monocyte reference set, and NK-cell peaks were used as the reference for NK/ILC cells. Duplicate peak coordinates within each broad cell type were removed, yielding 5,692, 46,035 and 2,543 reference peaks, respectively.

Reference peaks were intersected with the original ENCODE Registry v4 cCRE intervals (ENCFF420VPZ; 2,348,854 distinct cCREs) using a minimum overlap of 1 bp. This yielded 9,547, 71,797 and 4,152 reference-supported cCREs for T cells, monocytes and NK/ILC cells, respectively. Regions shared between different cell types were retained.

#### Regulatory candidate prioritization and evaluation

To evaluate the contribution of chromatin accessibility information to candidate regulatory-region prioritization, ATAC-informed prioritization was compared with prioritization based on genomic proximity using an independent PBMC scATAC-seq reference. Genes were assigned to the cell type with the highest Flex-M pseudobulk RNA expression normalized to 10,000 counts. Genes with tied maximum expression values were excluded.

Candidate cCREs were selected when their midpoints fell within ±100 kb of any annotated TSS of the corresponding gene. Fragments were assigned to cCREs using a minimum overlap of 1 bp, with each fragment counted once per overlapping cCRE. Accessibility scores were normalized to the total number of fragment–cCRE assignments within each platform and cell type.

The same candidates were prioritized in order of decreasing ATAC accessibility or, for the RNA-only baseline, increasing distance to the nearest TSS. Stable sorting in genomic order was used for tied values. Random-selection expectations were calculated from the proportion of reference-supported regions within each gene's candidate set.

Recovery was calculated by dividing the total number of reference-supported gene–region pairs recovered among the top $k$ candidates by the total number of reference-supported gene–region pairs across evaluated genes. Genes with at least one reference-supported candidate were included in the evaluation. Recovery was evaluated for $k$ = 1–50.

Paired bootstrap resampling was performed using 2,000 iterations. Genes were sampled with replacement within each cell type using random seed 77, and the same resampled gene sets were used for all prioritization approaches. Differences in recovery were summarized using bootstrap means and 95% percentile intervals.

Representative *CAMK4* and *CCR2* regions were selected from reference-supported cCREs among the top five candidates in both platforms and located more than 5 kb from the canonical transcript TSS. Accessibility tracks were generated in 100-bp bins, with each fragment counted once per overlapping bin, normalized to genome-wide fragment counts for the corresponding platform and cell type and plotted without smoothing.

#### Cost estimation

Sequencing depths were set at 10,000 RNA read pairs per cell for native Flex and Flex-M, 20,000 RNA read pairs per cell for 10x Multiome, and 50,000 ATAC read pairs per cell for both Flex-M and 10x Multiome. Sequencing costs were estimated using 150-bp paired-end reads at USD 2 per Gb. Reagent prices were converted to USD using an assumed exchange rate of KRW 1,350 per USD.

For native Flex and non-pooled 10x Multiome, exclusion rates were based on the manufacturer-reported multiplet rates, with the same rate as native Flex assumed for Flex-M. For genotype-pooled 10x Multiome, the total multiplet rate was estimated using the Satija Lab multiplexing cost calculator (Hafemeister and Satija, n.d.), which extrapolates loading-dependent multiplet rates from Chromium 3′ v2 chemistry. With four samples, one reaction and 24,570 desired post-demultiplexing barcodes, the calculator predicted 30,002 recovered barcodes and a total multiplet rate of 24.14%. For cost estimation, all modeled multiplets were treated as exclusions, including those not identifiable by genotype demultiplexing; unassigned barcodes were not modeled separately. Sequencing costs were calculated based on target cell numbers, and cost per retained cell was estimated after applying the corresponding exclusion rates (Supplementary Table S2).

#### References


The 1000 Genomes Project Consortium (2015). A global reference for human genetic variation. Nature 526, 68–74. https://doi.org/10.1038/nature15393.

10x Genomics (2022). Chromium Next GEM Single Cell Multiome ATAC + Gene Expression User Guide. Document CG000338, Rev F.

10x Genomics (2025a). GEM-X Flex v2—Gene Expression User Guide. Document CG000834, Rev B.

10x Genomics (2025b). Plate-based Sample Fixation for GEM-X Flex v2. Demonstrated Protocol CG000833, Rev A.

10x Genomics (2025c). Nuclei Isolation for Single Cell Multiome ATAC + Gene Expression Sequencing. Demonstrated Protocol CG000365, Rev D.

Büttner, M., Miao, Z., Wolf, F.A., Teichmann, S.A., and Theis, F.J. (2019). A test metric for assessing single-cell RNA-seq batch correction. Nat. Methods 16, 43–49. https://doi.org/10.1038/s41592-018-0254-1.

De Rop, F.V., Hulselmans, G., Flerin, C., Soler-Vila, P., Rafels, A., Christiaens, V., Bravo González-Blas, C., Marchese, D., Caratù, G., Poovathingal, S., et al. (2024). Systematic benchmarking of single-cell ATAC-sequencing protocols. Nat. Biotechnol. 42, 916–926. https://doi.org/10.1038/s41587-023-01881-x.

Di Tommaso, P., Chatzou, M., Floden, E.W., Prieto Barja, P., Palumbo, E., and Notredame, C. (2017). Nextflow enables reproducible computational workflows. Nat. Biotechnol. 35, 316–319. https://doi.org/10.1038/nbt.3820.

Domínguez Conde, C., Xu, C., Jarvis, L.B., Rainbow, D.B., Wells, S.B., Gomes, T., Howlett, S.K., Suchanek, O., Polanski, K., King, H.W., et al. (2022). Cross-tissue immune cell analysis reveals tissue-specific features in humans. Science 376, eabl5197. https://doi.org/10.1126/science.abl5197.

ENCODE Project Consortium, Moore, J.E., Purcaro, M.J., Pratt, H.E., Epstein, C.B., Shoresh, N., Adrian, J., Kawli, T., Davis, C.A., Dobin, A., et al. (2020). Expanded encyclopaedias of DNA elements in the human and mouse genomes. Nature 583, 699–710. https://doi.org/10.1038/s41586-020-2493-4.

Gayoso, A., Lopez, R., Xing, G., Boyeau, P., Valiollah Pour Amiri, V., Hong, J., Wu, K., Jayasuriya, M., Mehlman, E., Langevin, M., et al. (2022). A Python library for probabilistic analysis of single-cell omics data. Nat. Biotechnol. 40, 163–166. https://doi.org/10.1038/s41587-021-01206-w.

Granja, J.M., Corces, M.R., Pierce, S.E., Bagdatli, S.T., Choudhry, H., Chang, H.Y., and Greenleaf, W.J. (2021). ArchR is a scalable software package for integrative single-cell chromatin accessibility analysis. Nat. Genet. 53, 403–411. https://doi.org/10.1038/s41588-021-00790-6.

Hafemeister, C., and Satija, R. (n.d.). Multiplexing cost calculator. Satija Lab. https://satijalab.org/costpercell/ (accessed 1 December 2026).

Hao, Y., Hao, S., Andersen-Nissen, E., Mauck, W.M., 3rd, Zheng, S., Butler, A., Lee, M.J., Wilk, A.J., Darby, C., Zager, M., et al. (2021). Integrated analysis of multimodal single-cell data. Cell 184, 3573–3587.e29. https://doi.org/10.1016/j.cell.2021.04.048.

Huang, X., and Huang, Y. (2021). Cellsnp-lite: an efficient tool for genotyping single cells. Bioinformatics 37, 4569–4571. https://doi.org/10.1093/bioinformatics/btab358.

Huang, Y., McCarthy, D.J., and Stegle, O. (2019). Vireo: Bayesian demultiplexing of pooled single-cell RNA-seq data without genotype reference. Genome Biol. 20, 273. https://doi.org/10.1186/s13059-019-1865-2.

Jin, W., Ma, J., Rong, L., Huang, S., Li, T., Jin, G., and Zhou, Z. (2025). Semi-automated IT-scATAC-seq profiles cell-specific chromatin accessibility in differentiation and peripheral blood populations. Nat. Commun. 16, 2635. https://doi.org/10.1038/s41467-025-57931-2.

Korsunsky, I., Millard, N., Fan, J., Slowikowski, K., Zhang, F., Wei, K., Baglaenko, Y., Brenner, M., Loh, P.-R., and Raychaudhuri, S. (2019). Fast, sensitive and accurate integration of single-cell data with Harmony. Nat. Methods 16, 1289–1296. https://doi.org/10.1038/s41592-019-0619-0.

Li, H., Handsaker, B., Wysoker, A., Fennell, T., Ruan, J., Homer, N., Marth, G., Abecasis, G., Durbin, R., and 1000 Genome Project Data Processing Subgroup (2009). The Sequence Alignment/Map format and SAMtools. Bioinformatics 25, 2078–2079. https://doi.org/10.1093/bioinformatics/btp352.

Li, H. (2013). Aligning sequence reads, clone sequences and assembly contigs with BWA-MEM. arXiv:1303.3997 [q-bio.GN]. https://arxiv.org/abs/1303.3997.

Lopez, R., Regier, J., Cole, M.B., Jordan, M.I., and Yosef, N. (2018). Deep generative modeling for single-cell transcriptomics. Nat. Methods 15, 1053–1058. https://doi.org/10.1038/s41592-018-0229-2.

Martin, M. (2011). Cutadapt removes adapter sequences from high-throughput sequencing reads. EMBnet.journal 17, 10–12. https://doi.org/10.14806/ej.17.1.200.

Moore, J.E., Pratt, H.E., Fan, K., Phalke, N., Fisher, J., Elhajjajy, S.I., Andrews, G., Gao, M., Shedd, N., Fu, Y., et al. (2026). An expanded registry of candidate cis-regulatory elements. Nature. https://doi.org/10.1038/s41586-025-09909-9.

Stuart, T., Butler, A., Hoffman, P., Hafemeister, C., Papalexi, E., Mauck, W.M., 3rd, Hao, Y., Stoeckius, M., Smibert, P., and Satija, R. (2019). Comprehensive integration of single-cell data. Cell 177, 1888–1902.e21. https://doi.org/10.1016/j.cell.2019.05.031.

Weirauch, M.T., Yang, A., Albu, M., Cote, A.G., Montenegro-Montero, A., Drewe, P., Najafabadi, H.S., Lambert, S.A., Mann, I., Cook, K., et al. (2014). Determination and inference of eukaryotic transcription factor sequence specificity. Cell 158, 1431–1443. https://doi.org/10.1016/j.cell.2014.08.009.

Wolf, F.A., Angerer, P., and Theis, F.J. (2018). SCANPY: large-scale single-cell gene expression data analysis. Genome Biol. 19, 15. https://doi.org/10.1186/s13059-017-1382-0.

Wolock, S.L., Lopez, R., and Klein, A.M. (2019). Scrublet: Computational Identification of Cell Doublets in Single-Cell Transcriptomic Data. Cell Syst. 8, 281–291.e9. https://doi.org/10.1016/j.cels.2018.11.005.

Zhang, K., Zemke, N.R., Armand, E.J., and Ren, B. (2024). A fast, scalable and versatile tool for analysis of single-cell omics data. Nat. Methods 21, 217–227. https://doi.org/10.1038/s41592-023-02139-9.

Zhang, Y., Liu, T., Meyer, C.A., Eeckhoute, J., Johnson, D.S., Bernstein, B.E., Nusbaum, C., Myers, R.M., Brown, M., Li, W., et al. (2008). Model-based analysis of ChIP-Seq (MACS). Genome Biol. 9, R137. https://doi.org/10.1186/gb-2008-9-9-r137.

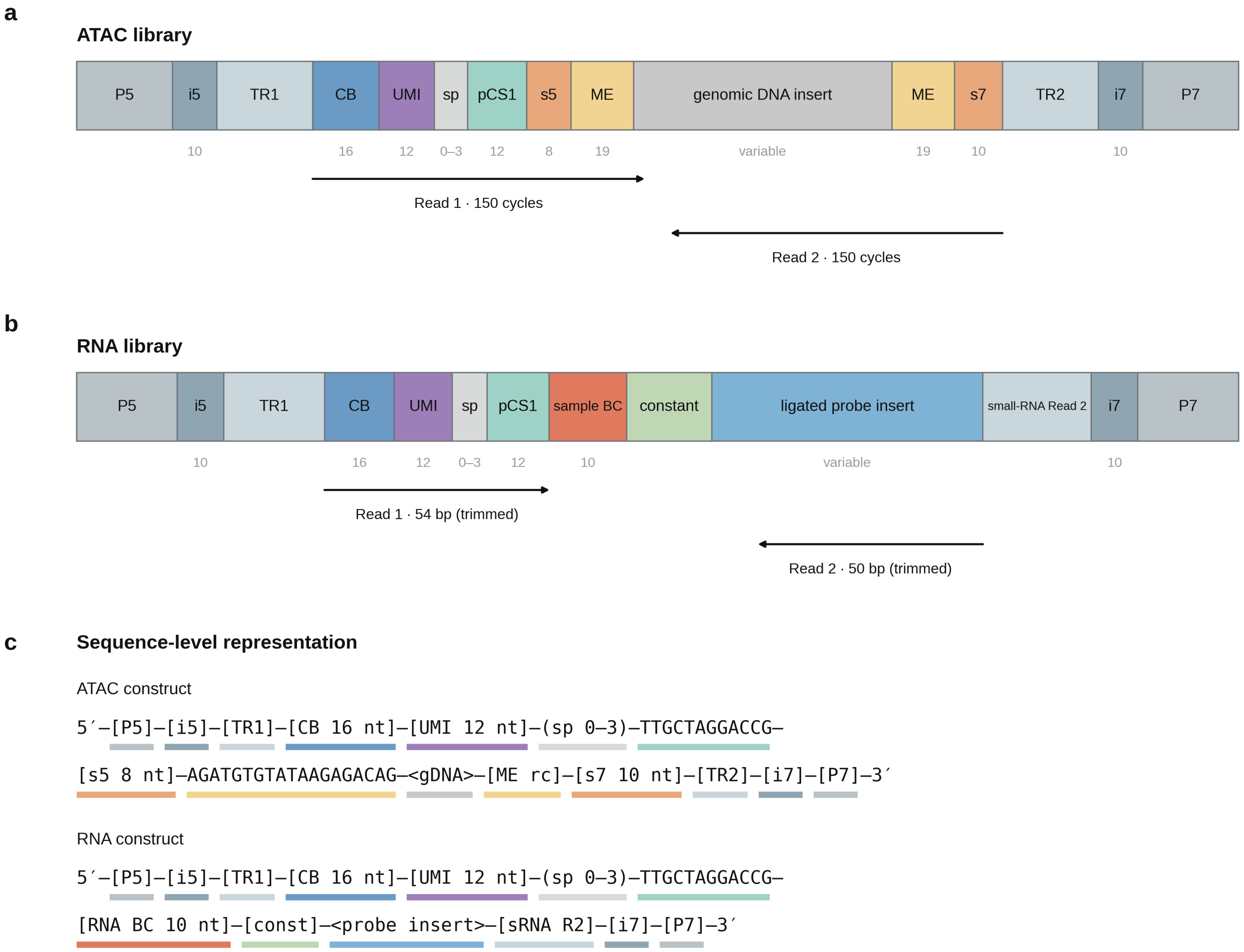


**Supplementary Figure S1. Flex-M RNA and ATAC library architectures.**

(a) ATAC library construct showing shared 10x cell barcode, UMI and pCS1 handle together with ATAC-specific s5/s7 donor indices and genomic insert. (b) RNA library construct showing the 10x cell barcode and probe-associated RNA sample barcode. RNA libraries were sequenced with 150-bp paired-end reads; the indicated 54-bp Read 1 and 50-bp Read 2 lengths correspond to the trimmed RNA reads used for Cell Ranger processing. (c) Sequence-level representations of the displayed strands and sequencing orientations. Custom oligonucleotide sequences and the donor-specific barcode assignments are provided in Supplementary Table S1; the figure is schematic and is not drawn to nucleotide scale. CB, cell barcode; BC, barcode; UMI, unique molecular identifier; sp, spacer; ME, mosaic end; rc, reverse complement; gDNA, genomic DNA; nt, nucleotides; const, constant sequence; TR1 and TR2, sequencing primer-binding regions; sRNA R2, small-RNA Read 2 sequence.

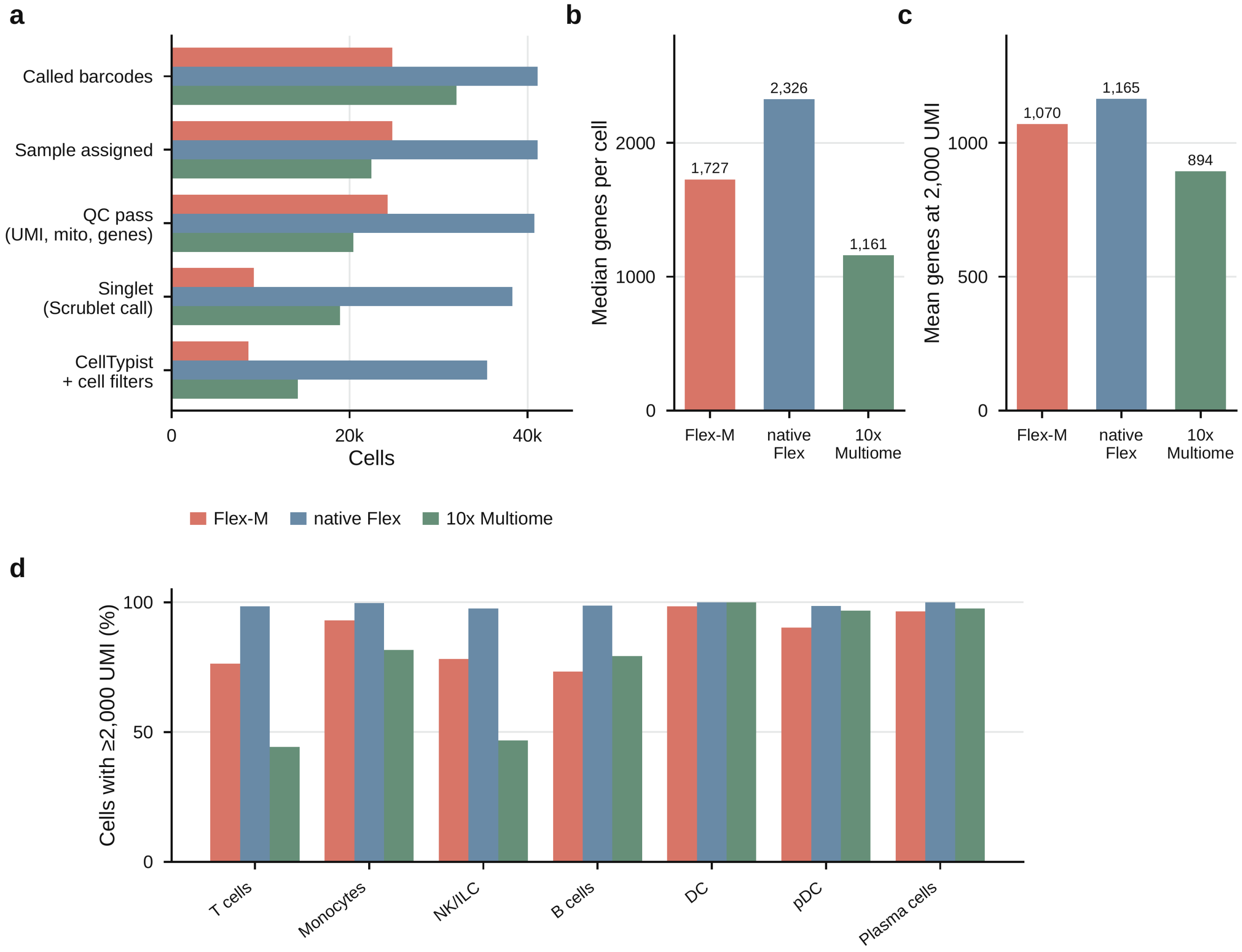



**Supplementary Figure S2. RNA preprocessing, cell retention and detection sensitivity.**

(a) Counts passing successive cell/barcode calling, sample assignment, RNA QC, doublet filtering and CellTypist annotation with additional cell filtering in Flex-M, native Flex and 10x Multiome. Flex-M retains 8,632 donor-resolved observations in the final analysis. Scrublet filtering accounts for a substantial fraction of exclusions in Flex-M (15,058 of 24,280 RNA QC-passed records); Scrublet thresholds were set separately for each platform (Materials and Methods). (b) Median detected genes per cell (Flex-M 1,727; native Flex 2,326; 10x Multiome 1,161). (c) Mean detected genes after downsampling to 2,000 UMIs per cell (Flex-M 1,070; native Flex 1,165; 10x Multiome 894). (d) Fraction of cells within each broad cell type with at least 2,000 UMIs.

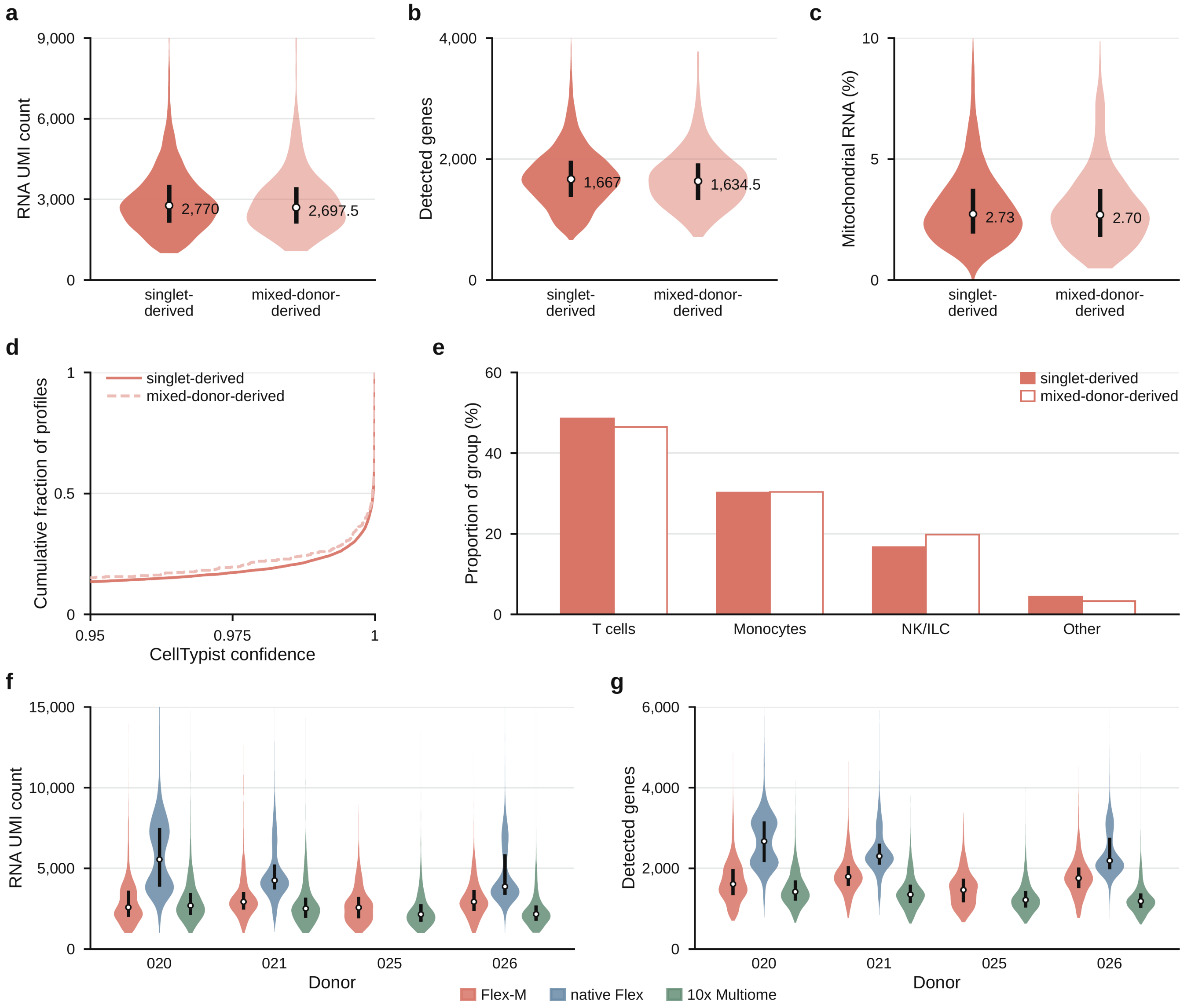



**Supplementary Figure S3. RNA quality of mixed-donor-derived profiles and donor-level consistency.**

(a–d) RNA UMI counts, detected genes, mitochondrial RNA fractions and CellTypist annotation confidence in singlet-derived ($n = 8,178$) and mixed-donor-derived ($n = 454$) Flex-M profiles. Two-sided Mann–Whitney $U$ tests yielded $P = 0.261$, 0.142, 0.313 and 0.256, respectively. The annotation-confidence empirical cumulative distribution function (ECDF) is displayed from 0.95 to 1.0 using all observations. (e) Broad cell-type composition of singlet-derived and mixed-donor-derived profiles across T cells, monocytes, NK/ILC cells and other cell types (chi-squared test, $P = 0.236$). (f, g) Donor-level distributions of RNA UMIs and detected genes by platform. Donor 025 has no native Flex sample. White dots and thick black bars in the violin plots indicate medians and interquartile ranges, respectively.

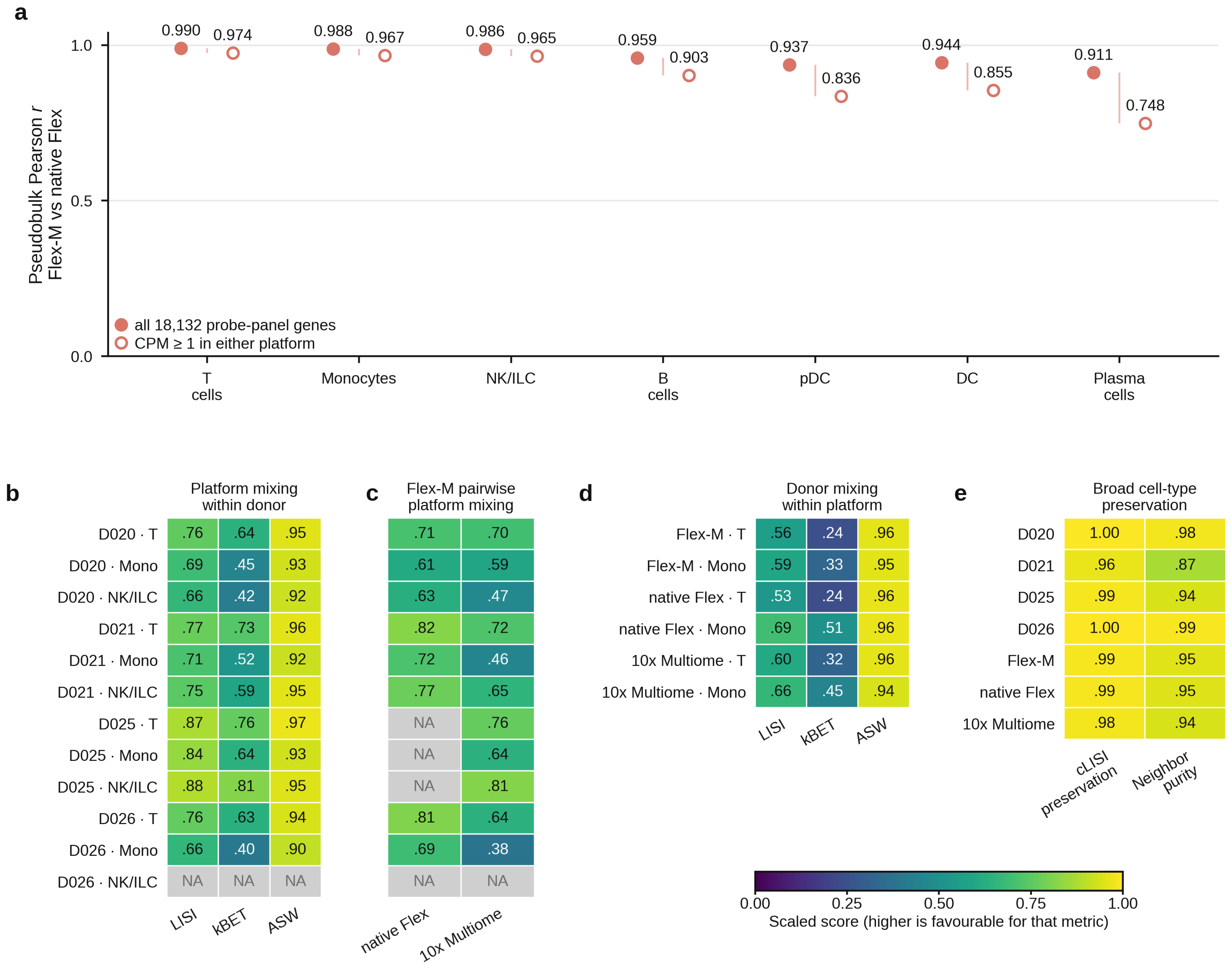


**Supplementary Figure S4. RNA profile agreement and integration performance.**

(a) Pearson correlations of Flex-M and native Flex log(1 + CPM) pseudobulk expression within seven PBMC cell types, shown for all 18,132 panel genes and for the expressed union (CPM ≥1 in either library). The contributing Flex-M cells from the three donors shared with native Flex (020, 021 and 026) numbered T 3,520, monocytes 1,970, NK/ILC 877, B 146, pDC 72, DC 62 and plasma cells 28 (6,675 total). (b) Platform mixing within available donor × broad-cell-type strata (scaled LISI, kBET acceptance, batch ASW). (c) Pairwise kBET acceptance (1 − rejection rate) for Flex-M versus native Flex or 10x Multiome in donor-specific scVI latent spaces, averaged over three sampling seeds. (d) Donor mixing within platform and broad-cell-type strata. (e) Broad cell-type preservation after integration, evaluated using scaled cell-type LISI (cLISI) and neighborhood purity. Integration metrics were summarized within eligible donor, platform and cell-type strata (Materials and Methods). Grey tiles denote unavailable or ineligible comparisons, including native Flex contrasts for donor 025 and some sparse donor-by-cell-type strata.

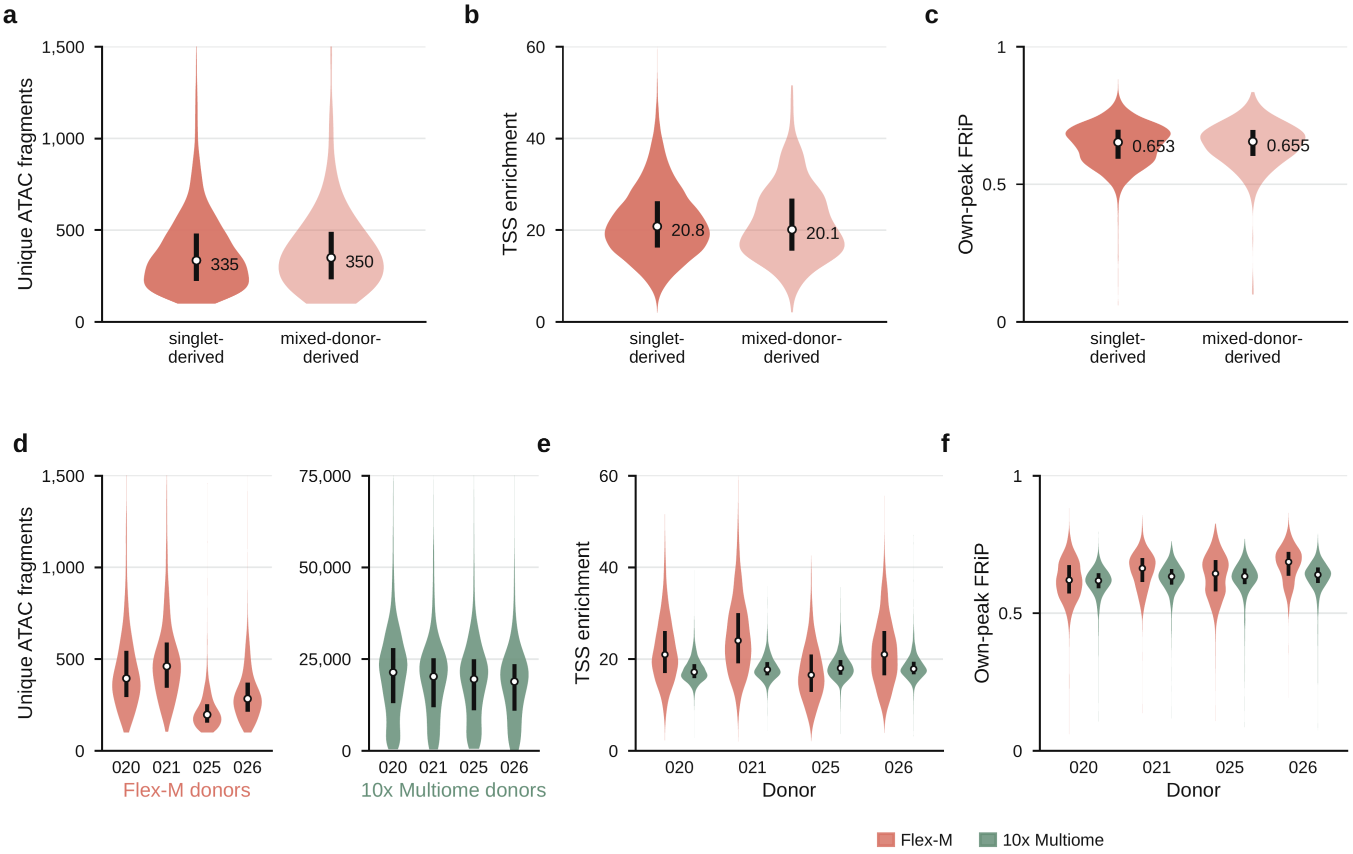


**Supplementary Figure S5. ATAC quality of mixed-donor-derived profiles and donor-level consistency.**

(a–c) Unique canonical fragments, ArchR TSS enrichment scores and own-peak FRiP in singlet-derived ($n = 7{,}801$) and mixed-donor-derived ($n = 431$) Flex-M profiles with at least 100 unique canonical fragments. Two-sided Mann–Whitney $U$ tests yielded $P = 0.404$, 0.560 and 0.757, respectively. (d–f) Donor-level distributions of unique ATAC fragments, TSS enrichment scores and own-peak FRiP by platform. The fragment-count axes in panel d differ between platforms (0–1,500 for Flex-M and 0–75,000 for 10x Multiome); observations outside the display range were retained in the underlying analysis. White dots and thick black bars indicate medians and interquartile ranges, respectively.

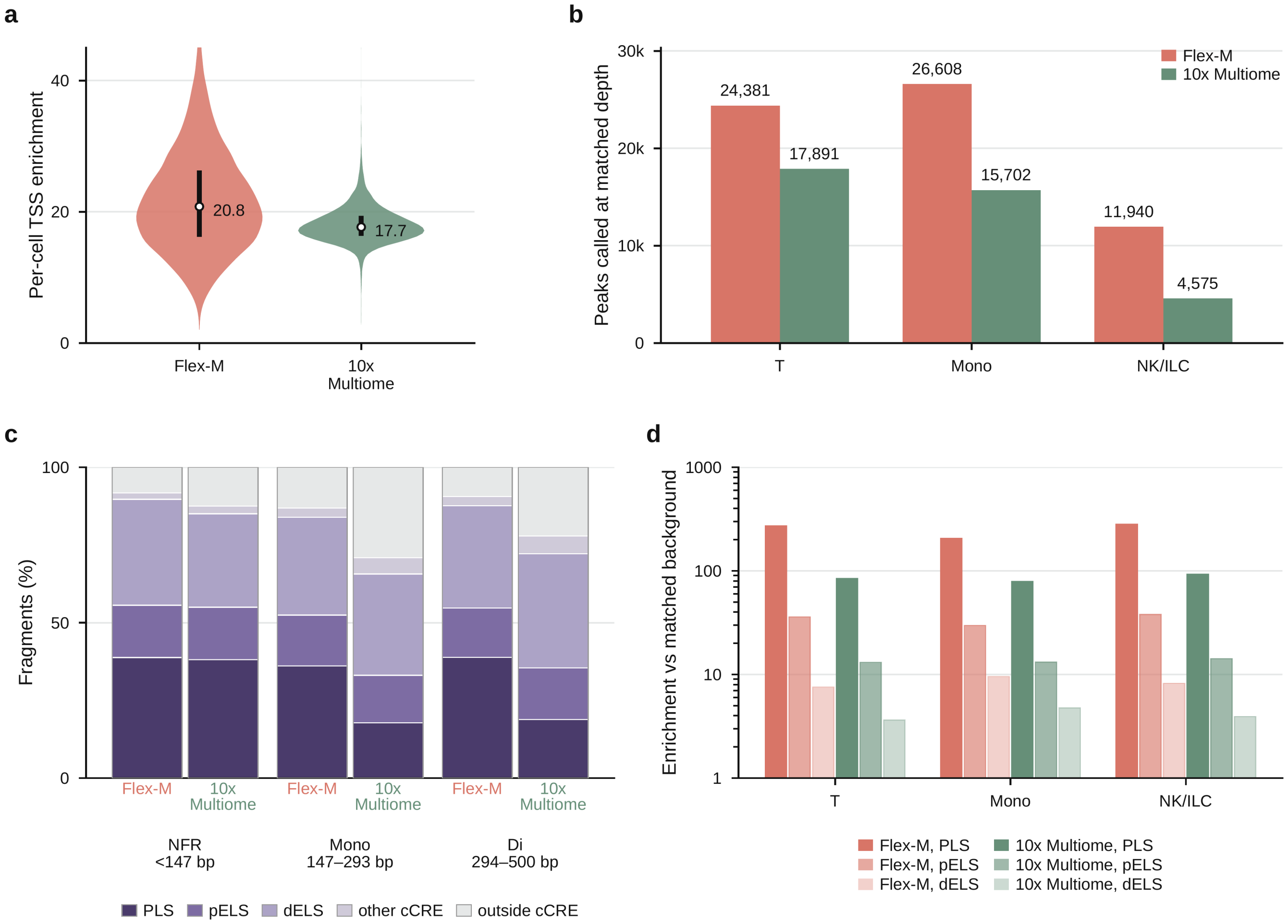


**Supplementary Figure S6. Fragment-level regulatory-region enrichment and depth-matched peak detection.**

(a) Per-cell TSS enrichment scores calculated using ArchR v1.0.3 (medians 20.79 and 17.67 for Flex-M and 10x Multiome, respectively). White dots and thick black bars indicate medians and interquartile ranges, respectively. (b) Numbers of cell-type pseudobulk peaks at matched cell and fragment depth: T cells 24,381 versus 17,891, monocytes 26,608 versus 15,702, and NK/ILC 11,940 versus 4,575 (Flex-M versus 10x Multiome). (c) Fragment distribution across original ENCODE cCRE classes stratified into nucleosome-free (less than 147 bp), mononucleosomal (147–293 bp) and dinucleosomal (294–500 bp) fragment-length classes, using ≥1-bp overlap and mutually exclusive class priority PLS > pELS > dELS > other cCREs > outside cCREs. (d) Fragment-density enrichment for PLS, pELS and dELS relative to chromosome-, width- and GC-matched genomic background intervals excluding original cCREs and pooled common peaks. Unmatched target intervals were excluded from both sides of the class-specific comparison. Each fragment was counted once per class if it overlapped any interval by at least 1 bp; classes were evaluated independently. Enrichment is the ratio of fragments per base pair in the target and merged background intervals.

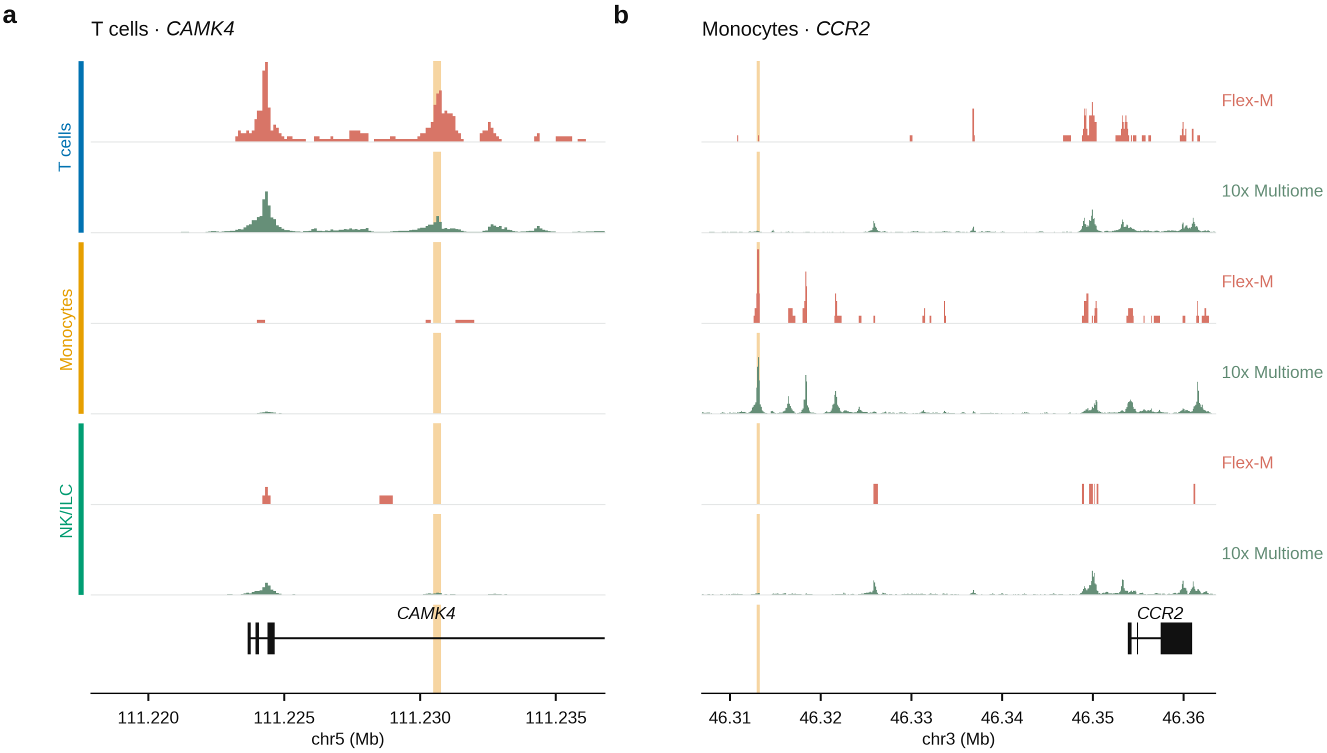



**Supplementary Figure S7. Illustrative genomic intervals prioritized using chromatin accessibility.**

(a) T-cell-associated candidate region within the first intron of *CAMK4* (chr5:111,230,481–111,230,775; EH38E2398425), approximately 6.2 kb from the canonical transcript TSS (ENST00000282356). The region showed preferential accessibility in T cells in both platforms and overlapped a Jin et al. (2025) CD8 naive T-cell marker peak ($\log_2$ fold change 1.932; false discovery rate (FDR) 0.00359). (b) Monocyte-associated candidate region upstream of *CCR2* (chr3:46,312,949–46,313,295; EH38E3510320), approximately 41.0 kb from the canonical transcript TSS (ENST00000445132). The region showed preferential accessibility in monocytes in both platforms and overlapped a CD14 monocyte marker peak ($\log_2$ fold change 3.66; FDR $2.6 \times 10^{-10}$). Colored tracks show cell-type pseudobulk accessibility profiles in FPM for Flex-M and 10x Multiome across T cells, monocytes and NK/ILC cells. Fragments contributed one count per overlapping 100-bp bin, normalized to total genome-wide fragments in the corresponding cell-type pseudobulk and plotted without smoothing. Track y-axes are omitted; limits are 0–21 FPM for panel a and 0–9 FPM for panel b. Gold shading marks the highlighted candidate region. Both examples are reference-supported cCREs selected from the top five candidates in both platforms and located more than 5 kb from the canonical transcript TSS.

### Supplementary Table S1. Flex-M oligonucleotide sequences

| Name | Sequence |
| --- | --- |
| iTn5_ME-top_1 | /5Phos/GAACTCAAAGATGTGTATAAGAGACAG |
| iTn5_ME-top_2 | /5Phos/GAAGAGTAAGATGTGTATAAGAGACAG |
| iTn5_ME-top_3 | /5Phos/GAATGTTGAGATGTGTATAAGAGACAG |
| iTn5_ME-top_4 | /5Phos/GACACCTAAGATGTGTATAAGAGACAG |
| iTn5_ME_pCS1_1 | /5Phos/CTGTCTCTTATACACATCTTTGAGTTCCGGTCCTAGCAA/3InvdT/ |
| iTn5_ME_pCS1_2 | /5Phos/CTGTCTCTTATACACATCTTACTCTTCCGGTCCTAGCAA/3InvdT/ |
| iTn5_ME_pCS1_3 | /5Phos/CTGTCTCTTATACACATCTCAACATTCCGGTCCTAGCAA/3InvdT/ |
| iTn5_ME_pCS1_4 | /5Phos/CTGTCTCTTATACACATCTTAGGTGTCCGGTCCTAGCAA/3InvdT/ |
| iTn5_TR2_1 | GTGACTGGAGTTCAGACGTGTGCTCTTCCGATCTACAGGTATTTAGATGTGTATAAGAGACAG |
| iTn5_TR2_2 | GTGACTGGAGTTCAGACGTGTGCTCTTCCGATCTTTCCATCTTTAGATGTGTATAAGAGACAG |
| iTn5_TR2_3 | GTGACTGGAGTTCAGACGTGTGCTCTTCCGATCTATTGATCGTTAGATGTGTATAAGAGACAG |
| iTn5_TR2_4 | GTGACTGGAGTTCAGACGTGTGCTCTTCCGATCTTGAATCTGATAGATGTGTATAAGAGACAG |
| ME-bottom | /5phos/CTGTCTCTTATACACATCT/3InvdT/ |
| ATAC pTR2 Primer | GTGACTGGAGTTCAGACGTGT |

### Supplementary Table S1 (continued). Donor and index assignments

| Donor | s5 top oligo | s5 bottom oligo | s5 index (8 nt) | s7 top oligo | s7 bottom oligo | s7 index (10 nt) | RNA sample barcode |
| --- | --- | --- | --- | --- | --- | --- | --- |
| 020 | iTn5_ME-top_1 | iTn5_ME_pCS1_1 | GAACTCAA | iTn5_TR2_1 | ME-bottom | ACAGGTATTT | A-B2 |
| 021 | iTn5_ME-top_2 | iTn5_ME_pCS1_2 | GAAGAGTA | iTn5_TR2_2 | ME-bottom | TTCCATCTTT | A-B3 |
| 025 | iTn5_ME-top_3 | iTn5_ME_pCS1_3 | GAATGTTG | iTn5_TR2_3 | ME-bottom | ATTGATCGTT | A-B4 |
| 026 | iTn5_ME-top_4 | iTn5_ME_pCS1_4 | GACACCTA | iTn5_TR2_4 | ME-bottom | TGAATCTGAT | A-B5 |

### Supplementary Table S2. Estimated costs of native Flex, Flex-M and 10x Multiome

| Item | Native Flex | Flex-M | 10x Multiome (genotype pooling) | 10x Multiome (no pooling) |
| --- | ---: | ---: | ---: | ---: |
| **Experimental design** | | | | |
| Number of samples | 4 | 4 | 4 | 4 |
| Droplet reactions | 1 | 1 | 1 | 4 |
| Target cells per sample | 20,000 | 20,000 | 7,500 | 10,000 |
| Total target cells | 80,000 | 80,000 | 30,000 | 40,000 |
| **Library preparation (USD)** | | | | |
| GEM-X Flex v2 Human, 4 samples (1000926) | 5,029.63 | 5,029.63 | — | — |
| Flex Sample Preparation v2 Kit (1000781) | 111.73 | 111.73 | — | — |
| Flex Gene Expression Chip Kit (1000791) | 527.78 | 527.78 | — | — |
| Dual Index Kit TS (1000251) | 16.74 | 16.74 | — | — |
| Multiome Reagent Bundle, 4 rxns (1000285) | — | — | 5,309.26 | 21,237.04 |
| Multiome Chip J Kit (1000230) | — | — | 522.22 | 522.22 |
| Single Index Kit N (1000212) | — | — | 16.74 | 66.98 |
| Dual Index Kit TT (1000215) | — | — | 16.74 | 66.98 |
| Additional Flex-M reagents | — | 111.11 | — | — |
| **Library preparation subtotal (USD)** | **5,685.88** | **5,796.99** | **5,864.97** | **21,893.21** |
| **Sequencing** | | | | |
| RNA read pairs per cell | 10,000 | 10,000 | 20,000 | 20,000 |
| ATAC read pairs per cell | — | 50,000 | 50,000 | 50,000 |
| RNA sequencing (Gb) | 240 | 240 | 180 | 240 |
| ATAC sequencing (Gb) | — | 1,200 | 450 | 600 |
| Total sequencing (Gb) | 240 | 1,440 | 630 | 840 |
| RNA sequencing cost (USD) | 480.00 | 480.00 | 360.00 | 480.00 |
| ATAC sequencing cost (USD) | — | 2,400.00 | 900.00 | 1,200.00 |
| **Sequencing subtotal (USD)** | **480.00** | **2,880.00** | **1,260.00** | **1,680.00** |
| **Total cost (USD)** | **6,165.88** | **8,676.99** | **7,124.97** | **23,573.21** |
| **Cost per target cell (USD)** | **0.08** | **0.11** | **0.24** | **0.59** |
| Estimated exclusion rate | 8.0% | 8.0% | 24.14% | 7.7% |
| Estimated retained cells | 73,600 | 73,600 | 22,758 | 36,920 |
| **Cost per retained cell (USD)** | **0.08** | **0.12** | **0.31** | **0.64** |

### Supplementary Table S2 (continued). Cost estimation notes

Costs were estimated from the 2026 Korean list prices (Daon BS), converted to USD at an assumed exchange rate of KRW 1,350 per USD, and sequencing consumables at USD 2/Gb, assuming paired-end 150-bp sequencing on a NovaSeq X Plus 25B flow cell.

Kit costs were allocated by the number of samples, reactions, chips or indices used. The 4-sample Flex v2 kit and one chip per experiment were assumed; additional Flex-M reagents were estimated at USD 111.11.

Costs exclude labor, instrument depreciation, shared consumables and genotype acquisition. Sequencing costs are based on target cells; estimated retained cells exclude only the losses modeled below, not other QC or incomplete droplet recovery.

Exclusion rates: native Flex, 8.0% same-barcode multiplets at 20,000 target cells/sample (10x Genomics, CG000834 Rev B); Flex-M, assumed the same rate; non-pooled 10x Multiome, 7.7% multiplets at 10,000 target cells/reaction (CG000338 Rev F). Genotype-pooled 10x Multiome: 24.14% total multiplets, modeled using the Satija Lab calculator (https://satijalab.org/costpercell/; four samples, one lane, 24,570 desired barcodes, 30,002 predicted recovered; Chromium 3′ v2 extrapolation). All modeled multiplets were assumed excluded, including non-identifiable multiplets (6.03%); unassigned barcodes were not modeled. Estimated retained counts are rounded to the nearest cell.
